# Active DNA demethylation upon pluripotency exit is affected by chromatin context and maintains 5fC/5caC symmetry at CpG-dyads

**DOI:** 10.64898/2026.12.22.776044

**Authors:** Thimo Müller, Simon D. Schwarz, Janine Waldvogel, Primo Schär

## Abstract

TET-dependent oxidation of 5-methylcytosine (5mC) is an established way to reshape a cell’s DNA methylome, but the extreme scarcity of 5-formyl- (5fC) and 5-carboxylcytosine (5caC) has limited their investigation. To better understand TET-TDG-dependent active DNA demethylation, we used pyridine borane treatment to map 5fC and 5caC at base resolution, in a non-discriminatory manner, in TDG-proficient and -deficient mouse embryonic stem cells (mESC) in naïve pluripotency and across two cell-state transitions towards differentiation. TDG-dependent excision of 5fC/5caC occurs genome-wide in all genomic contexts, with strongest activity at enhancers, whereas CTCF-binding sites and bivalent promoters carry abundant, stable 5fC/5caC with little turnover. Both genotypes undergo similar 5fC/5caC changes across transitions, indicating that TET activity drives these directional changes; part of the 5fC/5caC loss is independent of both TDG and cell division. TDG activity limits asymmetric CpG-dyad modification, particularly at enhancers. Changes in gene expression correlate with altered 5fC/5caC dynamics at gene bodies and nearby enhancers, where they accompany changes in enhancer RNA levels. Our work provides deep insight into the global 5fC/5caC landscape and its association with gene expression in differentiating mESC, and advances our understanding of the role of TDG-dependent active DNA demethylation in controlling these modifications.

## Introduction

DNA cytosine methylation plays a fundamental role in genome regulation. For instance, 5-methylcytosine (5mC) at a gene regulatory element can repel activating transcription factors (TFs), directly controlling transcription [1]. While DNA methylation is generally a stable epigenetic mark across the genome, it can exhibit high dynamism at specific sites, driven by active DNA demethylation [2]. Active removal of 5mC occurs by step-wise oxidation of 5mC to 5-hydroxy- (5hmC), 5-formyl- (5fC) and 5-carboxylcytosine (5caC) catalyzed by members of the Ten-Eleven Translocation (TET) protein family. These derivatives can be passively “diluted” by DNA replication and cell division [3–5], or, in the case of 5fC and 5caC, may be actively excised by the Thymine DNA glycosylase (TDG) and replaced by unmodified cytosines via DNA base excision repair (BER) [6–10]. Highlighting the importance of active DNA demethylation during embryonal development and cell differentiation, genetic ablation of TDG protein or catalytic activity were both shown to cause death in mouse embryos around day E10-E11 [11, 12] and to impair differentiation of mouse embryonic stem cells (mESC) [13]. Yet, due to extreme rarity of 5fC and 5caC (1:50’000, 1:300’000 Cs, respectively, in mESC) [7], and the associated detection challenges, our understanding of how their presence and repair influence cell fate remains incomplete. Early studies on 5fC and 5caC in mESC yielded deviating observations: some reported enrichment at poised and inactive regulatory elements but low levels at CpG-island (CGI) promoters [14, 15], while others found CGI promoters of active genes to be major sites of 5fC/5caC accumulation [16, 17]. These apparent discrepancies likely arise from differences in detection chemistry, enrichment bias, sequencing depth and genomic coverage, given the very low abundance of 5fC and 5caC, and limitations of earlier sequencing technologies. To address these limitations and provide deeper insight into 5fC and 5caC dynamics, we generated a genome-wide, base-pair resolution map of 5fC and 5caC (5fC/5caC) by using gentle pyridine borane (PB) conversion [18], followed by deep sequencing. Using PB-sequencing in an mESC model allowing inducible TDG disruption, we mapped the TDG-dependent 5fC/5caC landscape in naïve and primed pluripotency as well as a transition into early differentiation. This provides the most comprehensive analysis to date of how 5fC/5caC dynamics respond to differentiation cues and their correlation with gene expression changes during the transition from pluripotency into early mESC differentiation.

## Methods

### Cell lines and culture

4-OHT-inducible *Tdg* null mouse ESCs [19] were cultured under a controlled atmosphere (37°C, 5% CO2, 95% humidity) in “2i” medium (1:1 DMEM/F-12 (Gibco, 21331-020) and Neurobasal medium (Gibco, 21103-049) supplemented with N-2 (Gibco, 17502048), B-27 (Gibco, 17504044), 3 μM CHIR99021 (Axon Medchem, Axon 1386), 1 μM PD0325901 (Axon Medchem, Axon 1408), 1000 U/ml LIF (Millipore, ESG1107), 1x GlutaMAX (Gibco, 35050038), 0.5 mM sodium pyruvate (Sigma-Aldrich, S8636) and 0.6x Penicillin-Streptomycin (Gibco, 15140148) on gelatinized plates. mESCs were primed for differentiation, by 16 h cultivation in ES medium (DMEM (Gibco, 11960044), 15% heat-inactivated FBS Supreme (30 min @ 56°C, Pan BioTech, P30-3031), 1x GlutaMAX, 1 mM sodium pyruvate, 1x MEM Non-essential Amino Acid Solution (Sigma-Aldrich, M7145), 0.6x Penicillin-Streptomycin and 1000 U/ml LIF). For early differentiation, mESCs were cultivated for 24 h in ES medium, without LIF and 5 µM retinoic acid (Sigma-Aldrich, R2625).

#### Cell division estimation

For the assessment of cell duplication time during early differentiation, 200 k mESCs were seeded into a dish of 6-well plate. Upon initiation of differentiation by ESML conditions, seeded cells were counted again to verify the starting number of cells. Triplicates were then harvested after 16 h ESML and 24 h RA in three different experiments.

### Pyridine Borane Sequencing

Genomic DNA was extracted using the quick DNA miniprep plus kit (Zymo, D4069) according to the manufacturer’s instructions. To later assess the pyridine borane-mediated fC/caC to dihydrouracil (DHU) conversion rate, a PCR amplicon was generated from a pET28c plasmid using a 1:10. ratio of dCTP:5-formyl-dCTP (APExBio, B8117). Genomic DNA and spike-in were fragmented by sonication (Diagenode Bioruptor plus) to a fragment length of 300-500, and DNA was mixed with 0.01% of 5fC modified spike-in. Libraries were then prepared from 500 ng DNA using KAPA HyperPrep PCR-free kit (Roche, KK8505) according to manufacturer’s protocol. Subsequently, libraries were treated in an 80 µl reaction containing 0.6M NaAc (pH = 4.3) and 1 M pyridine borane (Thermo Fisher Scientific, 177010250) at 37°°C and 850 r.p.m. for 16 h. Converted DNA was purified with Zymo-IC columns and amplified for 4 cycles with KAPA Hifi HotStart Uracil+ ReadyMix PCR Kit (Roche, KK2800), where DHU are read as thymines. Libraries were sequenced PE150 on a NovaSeq X 25B flow cell to a ∼40x coverage per replicate. Library preparation (except pyridine borane treatment) and sequencing was performed at the genomics facility Basel.

### Total RNA-seq

RNA extraction was performed using the Direct-zol RNA Miniprep Kit (Zymo, R2053). Libraries were prepared using 500 ng of high-quality RNA using the TruSeq Stranded Total RNA (Ribo-Zero Gold) kit according to manufacturer’s protocol and sequenced PE150 on a lane of NovaSeq X 10B flow cell. Library preparation and sequencing was performed at the genomics facility Basel.

### Data Analysis

Bioinformatic analyses were generally performed using R version 4.5.1 and GenomicRanges (v. 1.62.0) [20] with indicated packages, provided through BioConductor [21].

#### Pyridine Borane Sequencing

Adaptors and low-quality sequencing reads were trimmed with Trim Galore! (v 0.6.10). Trimmed reads were mapped to the mm10 genome with masked endogenous Tdg locus and a custom miniTDG construct scaffold as well as a custom spike-in scaffold, using asTair (v. 3.3.2, https://bitbucket.org/bsblabludwig/astair/src/master/). Duplicate reads were removed using picard’s markDuplicate function. Methylation metrics were extracted using the extract function of MethylDackel (v. 0.6.1, https://github.com/dpryan79/MethylDackel), using --minDepth 10, --maxVariantFrac 50 to exclude SNVs and --methylKit for methylKit compatibility. Downstream analyses were performed on C’s present in all 18 samples with a coverage of at least 10, resulting in a total of 4.09×10^7^ individual included cytosines across 2.04×10^7^ CpGs, out of a total of 4.37×10^7^ cytosines or 2.19×10^7^ CpGs in the mm10 genome. For all subsequent analyses the mean was taken from three biological replicates.

#### Genome-wide bin analysis and assignment to chromHMM

For genome-wide bin analysis, the mm10 genome was binned into 2.73×10^6^ 1 kb windows, of which 2.49×10^6^ contain at least one C in a CpG context and were covered at least 10x per sample. When assigning bins to chromHMM states, taken from mESCs cultivated in ESML [22], bins located in more than one chromatin state were assigned to all overlapping states.

Enrichment was calculated relative to the mean distribution obtained from 100 independently repeated random samplings of the same number of regions as in the test group.

#### 5fC/5caC counting and differential modification analysis

5fC/5caC were quantified in described regions using methylKit’s regionCounts function (v 1.36.0) [23]. Differentially modified bins were identified using methylKit’ calculateDiffMeth function. A q-value of 0.05 was set as significance threshold. For 5fC/5caC coverage plots, regions of interest were binned into windows of 50 base pairs using bedtools’ [24] (v. 2.31.0) makewindows function. For each bin or region of interest, the mean modification level per C in CpG-context was calculated using bedtools’ map on methylKit-extracted metrics. Subsequently, the mean 5fC/5caC levels of all bins/regions was plotted.

#### 5fC/5caC dynamics over transitions

To compare 5fC/5caC dynamics between WT and TDG_null_ over cell state transitions, all bins with at least 10 CpGs and a mean modification rate of 0.33%, at any WT stage, were included. Euclidean distances were calculated between matched WT and TDG_null_ bins. For each group, the observed distance was defined as the mean Euclidean distance across all matched bins. Statistical significance was assessed using a permutation test in which TDG_null_ bins were randomly shuffled, Euclidean distances were recalculated between WT bins and the permuted TDG_null_ bins, and the resulting random distance was compared with the observed mean distance.

#### Approximating TDG activity

In order to approximate TDG activity (TDG_act)_ during the exit from pluripotency, we first selected CpGs that were detected with high confidence, i.e. with at least 120 reads shared between the three replicates of a condition, resulting in ∼38 mio CpGs. We also subset for CpGs with at least three positive 5fC/5caC reads per replicate of a TDG_null_ condition to ensure reliable modification detection, ending up with ∼150 k CpGs. We then corrected for 5fC/5caC modification loss through cell duplication by multiplying the observed 5fC/5caC level in WT and TDG_null_ mESCs, by the observed cell duplication factor in the corresponding cell state transition. 2i-ESML: 5fC/5caC_corrWT_ = 5fC/5caC_obsWT(ESML)_*2^0.757 and 5fC/5caC_corrTDGnull =_ 5fC/5caC_obsTDGnull(ESML)_*2^0.537; ESML-RA: 5fC/5caC_obsWT(RA)_*2^1.42 and 5fC/5caC_obsTDGnull(RA)_*2^1.438. TDG_act_ was then calculated by subtracting the corrected 5fC/5caC_corrWT_ from 5fC/5caC_corrTDGnull,_ arguing that the accumulated 5fC/5caC levels observed in TDG_null_ are the difference due to failed excision by TDG.

#### Ribodepleted RNA-Seq

Adaptors and low-quality sequencing reads were trimmed with Trim Galore! (v. 0.6.10). Trimmed reads were mapped to the mm10 genome with STAR [25] (v. 2.7.11), using the Mus_musculus.GRCm38.102.gtf scaffold modified with previously mentioned custom Tdg_construct and masked endogenous Tdg locus and --sjdbOverhang 149. Duplicates were marked using MarkDuplicates function of picard (v 3.0.0). The reads were counted using Subread’s[26] (v. 2.0.6) featureCounts with parameters -s 2 -p -g gene_id. Differential gene expression was performed using R package DESeq2 (v. 1.50.2)[27] generalized linear model. Transcripts per million were calculated using R package DGEobj.utils (v. 1.0.6). Enhancer transcripts were quantified using bamsignals’ (v. 1.42.0) bamCount function and normalized by library size normalization based on DESeq2’s size factors. Heatmaps were generated using variance stabilized values. MA and volcano plots show the log2 fold changes shrunken with the adaptive shrinkage estimator from ashr [28]. Promoter regions were defined as −1000 to **+**500 bp relative to the TSS for genes longer than 1,000 bp, and as −1000 to +200 bp for genes shorter than 1,000 bp. The nearest enhancer was defined as the closest region to the promoter of the respective gene and annotated by ChromHMM as “weak enhancer”, “strong enhancer”, or “enhancer”.

#### R packages for visualization

Following packages were used to visualize the data; factoextra (v. 2.2.0, for PCAs), ggplot2 (v. 4.0.3), ggthemes (v. 5.2.0), ComplexHeatmap (v. 2.26.1) [29], EnhancedVolcano (v. 1.28.2), ggpubr (v 1.0.0).

## Results

To assess the formation of 5fC and 5caC in a context of pluripotency and initiation of cell lineage commitment, we performed whole genome pyridine borane sequencing (WGPBS) to detect 5fC and 5caC in a non-discriminating fashion using an inducible TDG knock-out (TDG_null_) mESC model [19]. As TDG provides the only known activity for excision of 5fC and 5caC from DNA, its depletion leads to an accumulation of these intermediates, which was shown to be about 3-4 fold globally in a related mESC model [30]. Specifically, we examined DNA of TDG-proficient and TDG-depleted mESC in a naïve pluripotent state (2i+LIF medium, 2i), in a condition resembling primed pluripotency (ES-medium supplemented with LIF, ESML), and in an early differentiation stage induced by a 24 h pulse of 5 µM all-trans retinoic acid (RA) (Figure 1a).

**Figure 1.**
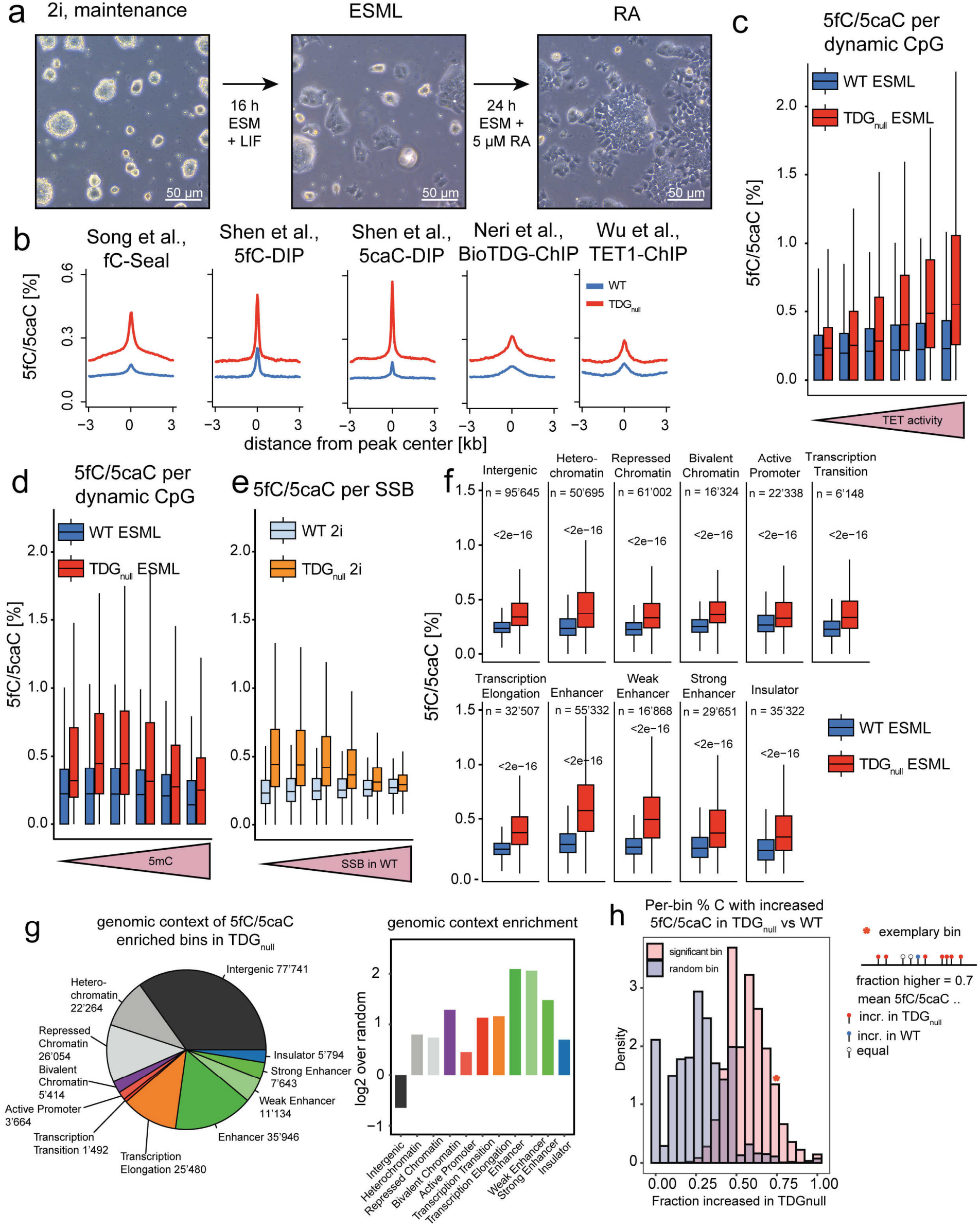
WGPBS extends previously reported data on 5fC/5caC abundance. **a** Experimental setup used in this study. mESCs were maintained in 2i condition, primed for differentiation by 16 h treatment with ES medium + LIF and early neural differentiation was induced by medium transfer to ESM containing 5 µM RA for 24 h. **b** 5fC/5caC coverage plots with values corresponding to the averaged modification level over publicly available ChIP-seq peaks (peak center +/− 3’000 bp). Number of peaks 5fC (n = 120’080) [15], 5fC (n =85’423) and 5caC (n=33’186) [14], BioTDG (n=73’006) [17], TET1 (n=60’380) [31]**. c, d** Boxplot of 5fC/5caC level per dynamic CpG [2] (dCpG) in WT (blue) and TDG_null_ (orange). 860’404 “low noise” dCpGs were grouped into sextiles based on their TET activity (**c**) or 5mC levels in WT mESCs (quantile 1: 0 to <= 9.5%, q2: > 9.5% to <= 22.5%, q3: > 22.5% to <= 39.1%, q4: > 39.1% to <= 54.6%, q5: > 54.6% to <= 67.5%, q6: > 67.5% to <= 95.1%) (**d**)**. e** 5fC/5caC levels over single-strand break sequencing (SSB-seq) peaks in TDG-proficient mESCs, stratified by normalized SSB-seq reads per peak [32]. **f** 5fC/5caC modification levels over the different chromatin states in ESML [22]. P-values are calculated by Welch’s t-test**. g** Distribution (left) and log2 enrichment of the distribution (right) of the 157’766 bins with enriched 5fC/5caC levels in TDG_null_ compared to the same number of randomly sampled regions**. h** The fraction of Cs with higher 5fC/5caC per bin with significantly enriched 5fC/5caC in TDG_null_ compared to TDG-proficient mESCs (red) and the same number of random bins (blue, n=157’766).

To date, the only genome-wide, base-resolution map of 5fC and 5caC in mESCs was generated using a bisulfite-based approach and covers approximately 1.35×10^7^ CpGs in a steady-state condition comparable to our ESML [17]. Using the milder pyridine borane conversion, we achieved a coverage of at least 10x for 2.04×10^7^ CpGs in all 18 replicates out of a total of 2.19×10^7^ CpGs in the mouse (mm10) genome. Of those, every C was on average covered 61.4x per replicate, yielding a potential median resolution of **≈** 0.5% modification per single CpG and condition. To control for successful pyridine borane conversion of 5fC to dihydrouracil, we spiked our samples with a DNA fragment amplified in the presence of 5-formyl-dCTP (5-formyl-dCTP:dCTP ratio of 1:10). Assuming equal incorporation probabilities of 5-formyl-dCTP and dCTP during fragment amplification, roughly 70% of 5fC in this spike-in DNA was converted to a T (Figure S1a), consistent with the conversion efficiency reported in the original publication of the method [18]. We then evaluated the consistency among biological replicates by performing principal component analysis on the 5fC/5caC levels at CpG dinucleotides in 1 kb bins across the genome (Figure S1b). This revealed a clear separation between TDG-proficient (WT) and deficient (TDG_null_) mESCs in the first dimension (x-axis), and a distinct separation between timepoints in the second dimension (y-axis) for TDG_null_ mESC but not for TDG-proficient mESC.

### WGPBS validates and expands insight into 5fC/5caC occurrence in mESCs

We next compared our data with previously published profiles of 5fC or 5caC abundance in mESCs (all done under ESML condition). To do so, we assessed 5fC/5caC modification levels measured in TDG-proficient and depleted mESCs in ESML across regions previously found to accumulate 5fC or 5caC in the absence of TDG by fC-seal [15] or by 5fC and 5caC DNA immunoprecipitation (DIP) [14]. This revealed a clear co-localization of 5fC/5caC signals in WT mESCs and the expected increase in mESC lacking TDG (Figure 1b, Figure S1c). In addition, we assessed 5fC/5caC distribution over chromatin immunoprecipitation (ChIP) data for BioTDG [17] and TET1 [31]. Both, in TDG-proficient and depleted mESCs, the 5fC/5caC signal was in good agreement with TDG and TET1 enrichment (Figure 1b). More recently, Ginno and colleagues investigated the DNA methylation/demethylation dynamics for 8×10^5^ (low-noise) CpGs [2], reporting substantial variation in TET activity between CpGs. Reasoning that higher TET activity would lead to higher 5fC/5caC levels in the absence of TDG, we grouped these dynamic CpGs based on their TET activity. While 5fC/5caC levels remained stable in WT mESCs regardless of the TET activity, higher TET activity was indeed associated with higher 5fC/5caC levels in TDG-depleted mESCs, indicating a good correlation and coordination between TET and TDG activities (Figure 1c).

Using the 5mC data from the same publication, we grouped CpGs according to their 5mC levels in WT mESCs and assessed 5fC/5caC across all methylation levels. In TDG-proficient and deficient mESCs 5fC/5caC was detectable in all quantiles with levels being highest at CpGs with low to medium 5mC modification (i.e., 17-45% 5mC) and lowest at CpGs with ∼50-100% 5mC (Figure 1d).

As TDG-mediated base excision generates DNA single-strand breaks (SSBs) during BER, we investigated averaged 5fC/5caC levels in regions previously shown to enrich SSBs (SSB peaks) [32] in the same mESC model. In TDG-proficient mESCs, we observed a slight increase of 5fC/5caC with increasing SSBs peak strength (Figure 1e). In TDG-depleted mESCs, 5fC/5caC accumulated comparably until the 3^rd^ sextile. Upon stronger SSB-enrichment, however, 5fC/5caC accumulation surprisingly dropped close to the level observed in TDG-proficient mESCs, indicating that in these SSB-rich regions TDG-mediated BER contributes less to 5fC/5caC excision and SSB formation.

### TDG activity varies with genomic contexts

Previous reports about TDG-dependent excision of 5fC/5caC mainly focused on specific regulatory or repetitive regions. We leveraged the near-complete genome-wide coverage of our dataset and assessed 5fC/5caC distribution in 1 kb bins throughout the genome (2.49×10^6^ bins). We calculated the percentage of C modification (5fC or 5caC) per C in CpG-dinucleotides for each bin. In 1.61×10^6^ (64%) bins, we found the levels of 5fC/5caC increasing upon TDG depletion, while 7.89×10^5^ (32%) bins showed higher 5fC/5caC in TDG-proficient mESC cultivated in ESML. After correction for statistical significance (adjusted p-val < 0.05), 1.58×10^5^ bins (6.3%) showed significantly more 5fC/5caC in TDG-deficient mESC, while 2.29×10^3^ (0.09%) showed significantly higher 5fC/5caC in TDG-proficient mESCs, i.e. a loss of 5fC/5caC in TDG-deficient mESCs (Fig. S1d, e). In the following, we will refer to regions showing increased 5fC/5caC in TDG-deficient mESC as regions of TDG activity.

To relate 5fC/5caC levels to genomic contexts, we integrated our total data with public chromHMM annotations from mESCs cultivated in ESML [22]. Notably, TDG_null_ mESCs showed a significant increase in 5fC/5caC across all genomic contexts examined, albeit to varying degrees (Figure 1f). This suggests that both TET-mediated oxidation of 5mC and its derivatives as well as TDG-dependent excision of 5fC/5caC take place throughout the entire genome of mESC in all three conditions of pluripotency and early cell specification (Figure S1f, g). To facilitate computational handling and understand genomic distribution better, we assigned each bin to its overlapping genomic context (Figure S1h). With the notable exception of intergenic regions, bins with high TDG activity (i.e. strong increase of 5fC/5caC upon TDG depletion) were overrepresented in all genomic contexts examined, relative to randomly sampled 1 kb bins. The strongest overrepresentation was observed at enhancer regions (Figure 1g), whereas regions with decreased 5fC/5caC in TDG-deficient mESCs are overrepresented in intergenic regions and active promoters (Figure S1i). Together, these data show that generation and TDG-dependent excision of 5fC and 5caC are neither confined to, nor excluded from any specific genomic context, extending previous knowledge of the occurrence and distribution of these base modifications. This is in agreement with Ginno and colleagues’ report that TET1-mediated oxidation of 5mC occurs in all genomic contexts [2]. Moreover, the unexpected finding that a small subset of bins show loss of 5fC/5caC in TDG-deficient mESC might indicate a mistargeting of TET in the absence of TDG, although interesting, this won’t be the focus of this study.

Lastly, we addressed whether TDG activity is coordinated across larger genomic regions (bins) or restricted to individual sites. To this end, we tested whether the significant enrichment of 5fC/5caC in bins with high TDG activity is driven by one, or a few, frequently modified C (e.g., “traffic light CpGs” [33]) or whether a majority of Cs within these bins show increased modification upon TDG depletion. In the 1.6×10^5^ bins with high TDG activity, 57.9% of Cs show higher modification levels upon TDG depletion (Figure 1h), compared with 27.6% in regions lacking significant 5fC/5caC upon TDG depletion. Hence, the increase in 5fC/5caC upon TDG depletion is distributed across many CpGs within a region rather than concentrated at one or a few “traffic light CpGs”. However, it remains to be elucidated whether such an accumulation of 5fC/5caC would occur within a clear sub-population of cells or whether these are evenly spread throughout the whole population.

Taken together, the genome-wide, bin-based analysis shows that TDG-dependent excision of 5fC/5caC is not limited to specific genomic contexts, but occurs throughout the mESC genome, with the strongest activity at enhancers, and is broadly distributed across CpGs within regions rather than concentrated at a few “traffic light CpGs”.

### TDG depletion exposes genome-wide, enhancer-centered changes of TET activity during cell state transitions as well as a TDG-independent route of 5fC/5caC loss

We next investigated how the 5fC/5caC landscape evolves during the two cell state transitions in TDG-proficient mESCs. To address this, we analyzed the subset of 1 kb bins containing at least 10 CpGs and a mean 5fC/5caC modification of at least 0.33% in TDG-proficient mESCs across all conditions (n=220’774). For each bin, we calculated the change in 5fC/5caC across both cell state transitions and assigned it to one of 25 distinct categories based on the sequential 5fC/5caC changes (Figure 2a, b, columns 1, 2). The change across each transition was categorized as “stable” (log2FC <= 0.3785, corresponding to less than a 30% increase or decrease), “up” or “down” (log2FC > 0.3785 & < 1 or log2FC < −0.3785 & > −1) or “strongly up” or “strongly down” (log2FC > 1 or log2FC < −1, corresponding to a 100% increase or decrease). Overall, 73% of all assessed bins underwent changes in 5fC/5caC levels. Relative changes in 5fC/5caC during differentiation were largely similar in TDG-deficient and proficient mESCs (Figure S2a); matched WT and TDG_null_ bins were significantly closer in Euclidean distance than WT and randomly shuffled TDG_null_ bins in 21 of 25 categories, covering 96.5% of all bins (Figure S2b, columns 3-5). The similarity of relative 5fC/5caC changes in WT and TDG_null_ was not only visible in the “direction” of modification change (e.g. “up-up” or “stable-up”) but also in the genomic context of observed changes (Figure 2b, columns 6-9, Figure S2c). For example, CpGs with stable modification throughout both transitions (“stable-stable”) were enriched at active promoters in both genotypes. These data show that depletion of TDG barely affects the targeting of TET activity or localization during early mESC differentiation, and that the 5fC/5caC changes observed in TDG_null_ mESCs can be used to infer TET activity and thereby sites of active DNA demethylation in mESCs. Thus, TDG depletion exposes the underlying TET activity: gains in 5fC/5caC mark sites that gain demethylation dynamics, whereas losses mark sites that lose them.

**Figure 2.**
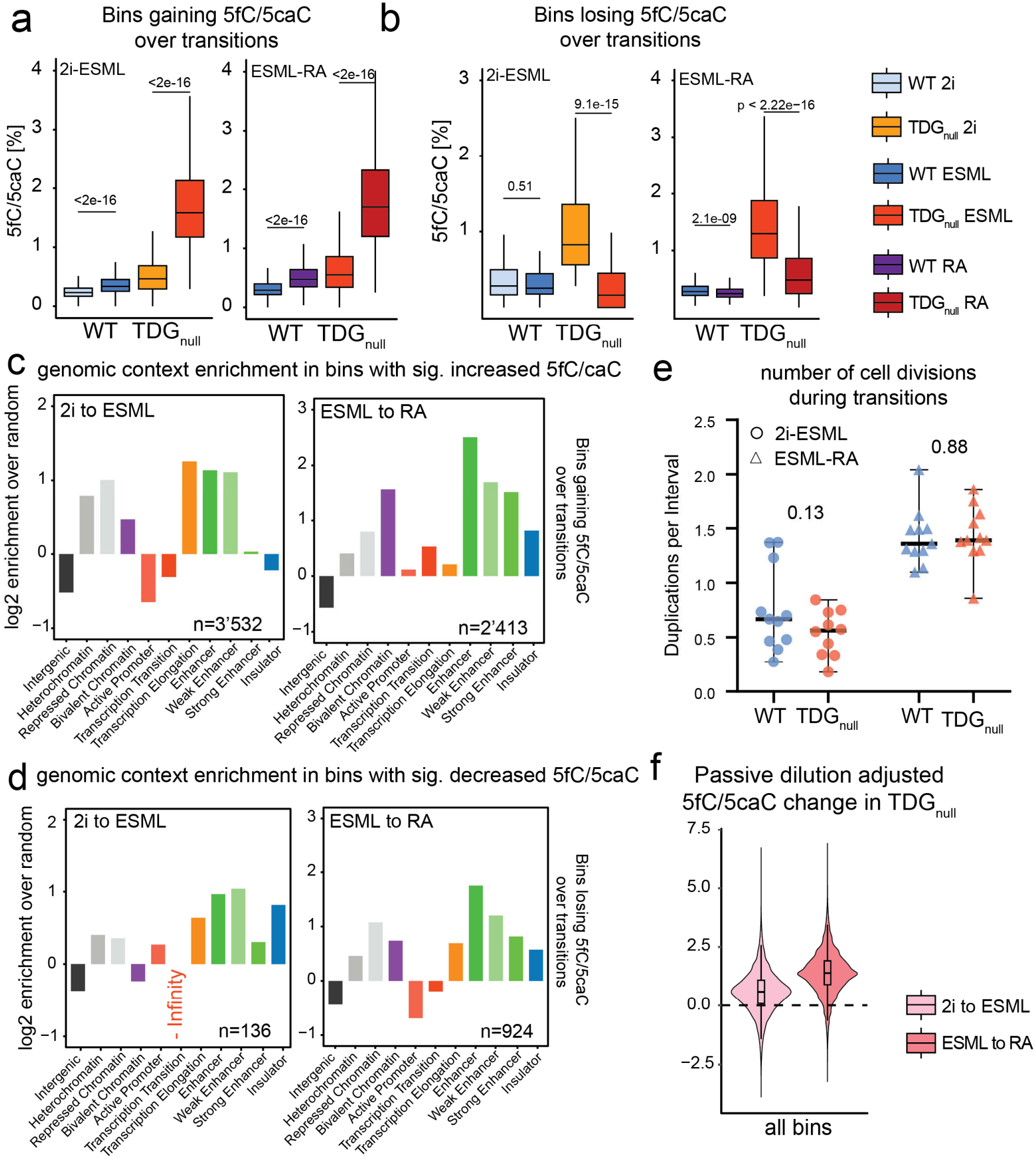
TDG_null_ mESCs reveal high TET and TDG activity at enhancers across cell state transitions. **a,b** 5fC/5caC % per bin in significantly altered bins over indicated transitions. Bins significantly gaining (**a**) and losing (**b**) 5fC/5caC. P-values are calculated by Welch’s t-test. **c** Log2 genomic enrichment over random of 3’532 bins significantly gaining 5fC/5caC from 2i to ESML (left), and 2’413 bins significantly gaining 5fC/5caC from ESML to RA (right). **d** Log2 genomic enrichment over random of 136 bins significantly losing 5fC/5caC from 2i-ESML (left), and 924 bins significantly losing 5fC/5caC from ESML to RA (right). **e** Number of cell duplications of WT and TDG_null_ mESCs undergoing 2i-ESML and ESML-RA transitions. P-values are calculated by Student’s t-test **f** Cell cycle adjusted 5fC/5caC values over all bins.

We then set out to identify genomic regions undergoing the most pronounced changes in active DNA demethylation across the cell state transitions, performing differential modification analysis over the 1 kb bins between cell states. TDG-proficient mESCs showed only a handful of significantly altered regions (2i to ESML, down = 0, up = 3; ESML to RA, down = 7, up = 13). In TDG-deficient mESCs, however, the number of bins significantly changing 5fC/5caC was substantially higher, exposing unprocessed changes of TET activity (2i to ESML, down = 136, up = 3’532; ESML to RA, down = 924, up = 2’413). Although the observed change in TET activity was more pronounced in TDG-deficient mESCs, the same general direction of 5fC/5caC change was also observed in TDG-proficient mESCs (Figure 2a, b), akin to our analyses in Figure S2a-c. Using bins with significantly changing 5fC/5caC in TDG_null_ mESCs across cell state transitions as a proxy for changes in TET activity, we assessed in which genomic contexts TET activity changes most. Regions with a significant gain or loss of 5fC/5caC across cell state transitions were most strongly enriched at enhancers, whereas active promoters were not prominently represented or were even underrepresented (Figure 2c, d), in agreement with the analysis of all genomic bins (Figure S2b).

While the accumulation of 5fC/5caC upon TDG depletion has been reported and is expected from its role in active DNA demethylation, the loss of these modifications in TDG-depleted cells is counterintuitive. Given that TDG provides the, so far, only known activity for 5fC/5caC excision, such loss is likely the cause of passive dilution during cell division [3–5]. To address this directly, we measured the number of cell divisions occurring in our defined experimental setup (Figure 1a). This resulted in roughly 0.76 and 0.54 cell divisions for WT and TDG_null_ mESCs in the 16 h of 2i to ESML transition, respectively, and 1.42 and 1.44 for WT and TDG_null_ mESC during the 24 h of ESML to RA transition (Figure 2e). We then corrected for passive dilution in all bins showing a significant loss of 5fC/5caC across transitions in TDG_null_ mESCs. For 131 of the 136 bins with a significant loss over the first transition, the number of cell divisions was not sufficient to explain the 5fc/5caC loss (Figure S2d). Likewise, passive dilution alone could not account for the loss of 5fC/5caC at 457 of the 924 bins in the second transition. Expanding this analysis to all 2.5×10^6^ sufficiently covered bins, passive dilution could not explain the 5fC/5caC loss at 6.0×10^5^ (24%) bins in the first transition and 2.5×10^5^ (10%) bins in the second (Figure 2f). While TDG- and passive dilution-independent removal of 5fC/5caC has been shown in zygotes [34], our data indicate a TDG- and passive dilution-independent removal of 5fC/5caC in mESCs for the first time.

Together, these data show that TDG depletion exposes dynamic, enhancer-centered changes in TET activity across cell state transitions, together with a loss of 5fC/5caC that cell division alone cannot explain

### TDG activity at single cytosines uncovers its genomic distribution, regional extent and context-specific regulation of 5fC/5caC turnover

Because absolute measurements of a DNA modification do not capture its dynamic nature, i.e. the cyclical (de-)modification proposed for active DNA demethylation [2, 35], we sought to increase the resolution of our analysis and approximate TDG activity at single Cs (per CpG) in our model. After stringent filtering for reliable technical detection (> 120 reads per condition) and reliable biological modification (> 3 positive modification calls in any TDG_null_ sample), 149’319 Cs remained. We then corrected for 5fC/5caC loss through cell duplication for both transitions (2i-ESML or ESML-RA) and finally subtracted 5fC/5caC values in TDG-proficient mESCs from those in TDG-deficient mESCs, taking the observed increase of 5fC/5caC following TDG-depletion as a value of TDG activity (Figure S3a). This showed that the majority of interrogated Cs exhibit TDG activity (>0).

During the transition from ESML to RA, the amount of Cs with positive TDG activity increased from 65% to 78% (Figure 3a), aligning with the observed increase in oxidative 5mC derivatives in cell differentiation [37]. Consistent with the bin-based analysis, a considerable fraction of Cs showed “negative” TDG activity during the 2i-ESML (35%) and ESML-RA transitions (22%), again indicating a loss of 5fC/5caC that is independent of both TDG and cell division, or, alternatively, reduced site-specific TET activity in the absence of TDG. Allowing for technical variation, we classified C as “stable” when the calculated TDG activity was 0 +/− 2.5, as “negative” when it was <-2.5, as “low” when it was 2.5-10, as “intermediate” when it was 10-20 and as “high” when it was >20. When we overlapped these classes with the previously used genomic contexts, we observed, consistent with the bin-based analyses, (Figure 1f), positive TDG activity across all genomic contexts (Figure 3b, Figure S3b), with Cs of high TDG activity enriched at enhancers. Notably, “stable” Cs with steady 5fC/5caC levels but no apparent TDG activity were enriched at insulator regions, bivalent chromatin and at transcriptional transition sites. Genomic insulators commonly contain binding sites of the CCCTC-binding factor CTCF, whose binding was shown to be inhibited by DNA methylation but not by 5caC [38]. Consistent with this, TDG depletion was shown to give rise to de novo CTCF binding at 5caC-containing sequences [36], although the biological relevance of which remains unclear. With the increased sensitivity of our 5fC/5caC detection, we found that natural CTCF binding sites in mESCs cultured in ESML display a median level of ∼2% (mean ∼5%) 5fC/5caC (Figure S3c), which is high compared to other genomic regions, and show low TDG activity (Figure 3c). This is consistent with CTCF binding to carboxylated cytosines *in vivo*. In contrast sites at which CTCF binding is induced by TDG depletion, carry lower 5fC/5caC levels in WT mESC than natural CTCF binding sites (Figure S3c) but show significantly higher TDG activity, which increases during differentiation (Figure 3c). This indicates that TDG actively removes 5caC at these sites and thereby prevents CTCF-binding. Accumulation of 5fC/5caC (upon shRNA-mediated depletion of TDG) at regions carrying bivalent chromatin marks was reported previously [14] and TDG has been implicated in the regulation of genes with bivalent promoters [11]. In our data, bivalent regions defined by chromHMM were highly enriched in Cs with stable modification, i.e. low TDG activity in the EMSL-RA transition (Figure 3b). Outside of gene promoters, bivalent regions carried low to intermediate absolute 5fC/5caC levels, which increased upon TDG depletion but showed very low TDG activity after correction for cell division (Figure S3d). Within gene promoters, in contrast, bivalent regions carried very high absolute 5fC/5caC levels, even in WT mESCs, but showed no evidence of TDG activity (Figure S3d). These data indicate that 5fC/5caC is an abundant and stable base modification at bivalent promoters, with little or no TDG-mediated turnover - considerably less than at non-bivalent promoters (Figure S3d).

**Figure 3.**
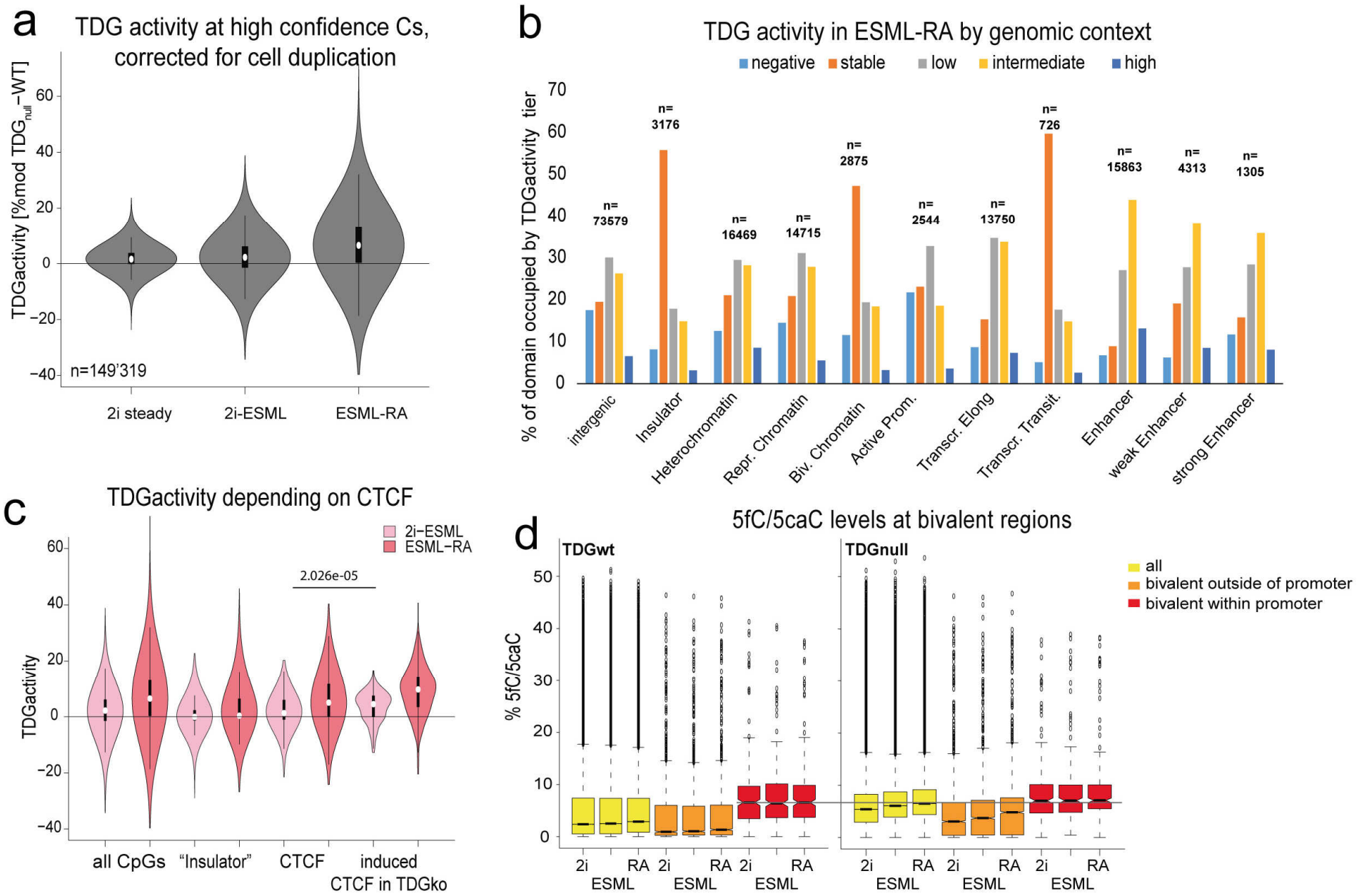
TDG activity at single cytosines uncovers its genomic distribution, regional extent and context-specific regulation of 5fC/5caC turnover. **a** Calculated TDG activity of 149’319 CpGs. The “2i steady” condition served as a baseline for comparison and was not corrected for cell duplication. **b** Distribution of high-confidence CpGs per chromHMM [22] domains, grouped by TDG activity. Numbers above bars indicate total number of overlapping CpGs per domain. **c** TDG activity during cell state transitions indicated of CpGs located at chromHMM insulator regions or CTCF peaks detected in TDG-depleted cells [36] **d** Percent 5fC/5caC modification of CpGs within bivalent regions overlapping with promoters (TSS+500/−2000 bp) or not.

We next addressed the regional extension of TDG activity by comparing the behavior of neighboring Cs in relation to a reference C, in an un-stranded manner. Cytosines with intermediate TDG activity, for instance, were surrounded by Cs with similar TDG activity across a window of +/− 1000 bp (Figure S3e). We then calculated the spearman correlation of TDG activity between a reference C and its neighboring Cs as a function of distance. The correlation was very high (∼0.75) for the immediate neighbors, i.e. an adjacent C or the C in the opposite strand of the CpG dyad. It dropped to ∼0.4 beyond 2 bp, i.e. past the CpG dyad, remained largely stable up to a ∼250 bp, and decreased further at larger distances (Figure S3f). These data indicate that TDG-mediated processing of 5fC/5caC is generally similar within a genomic region but can differ between neighboring CpGs. The two cytosines of a CpG dyad, however, and to a lesser extent the immediate neighbors show highly similar TDG activity.

### TDG maintains modification symmetry at CpG-dyads

The very high correlation of TDG activity at a +1 position relative to a reference C may reflect the C on the opposite strand of the CpG dyad, which prompted us to investigate the symmetry of 5mC turnover. It was previously proposed that 5mC oxidation in methylated CpG dinucleotides occurs predominantly asymmetrically, affecting one strand of a given dyad [17, 39–41]. We re-visited the question, taking advantage of the increased coverage in our data and first investigated genome-wide modification symmetry in a subset of CpG-dyads with modification levels of >= 1% for each C in a CpG in both TDG-proficient and TDG-deficient mESCs. We then plotted the relative difference of 5fC/5caC from the CpG on one strand to the complementary CpG (Figure 4a). This revealed both symmetrical and asymmetrically modified CpG dyads. Notably, while in WT mESC symmetrical modification was predominant, asymmetrical modification was more pronounced in TDG-depleted cells (Figure 4b), implicating TDG in the maintenance of 5mC oxidation symmetry. To further investigate the symmetry of 5fC/5caC modification, we calculated the relative difference in modification between the two cytosines of each CpG dyad, separately for each genotype. We classified CpGs with a relative difference below 0.2 as symmetrically modified and those with a relative difference above 0.67 as asymmetrically modified. This classification revealed that regions with a high proportion of stable Cs (Figure 3b), such as insulators and bivalent promoters, were enriched for asymmetrically modified Cs. In contrast, enhancers and gene body regions lost symmetry upon TDG depletion (Figure 4c). We then matched CpGs with modification levels of >= 1% at both Cs, in both TDG-proficient and TDG-deficient mESCs, to the Cs with determined TDG activity. This showed that high TDG-dependent excision of 5fC/5caC is associated with modification symmetry (Figure 4d). We extended this analysis by setting different modification-level cutoffs to better control for technical and biological noise (from 0.33% to 2% 5fC/5caC level) (Figure 4e, Figure S4 a, b). Applying these cutoffs, we found that in TDG-proficient mESCs, CpGs in regions with high TDG activity displayed higher modification symmetry than random control regions. In TDG-deficient mESCs, asymmetry was more pronounced in both regions with high TDG activity and random control regions, indicating a general contribution of TDG to symmetry. These results suggest that TET-mediated oxidation of 5mC and its derivatives generates both symmetric and asymmetric modification patterns, and that TDG activity limits the accumulation of asymmetrically modified 5fC/5caC, particularly at enhancers and transcriptionally elongating regions (Figure 4c, d).

**Fig 4.**
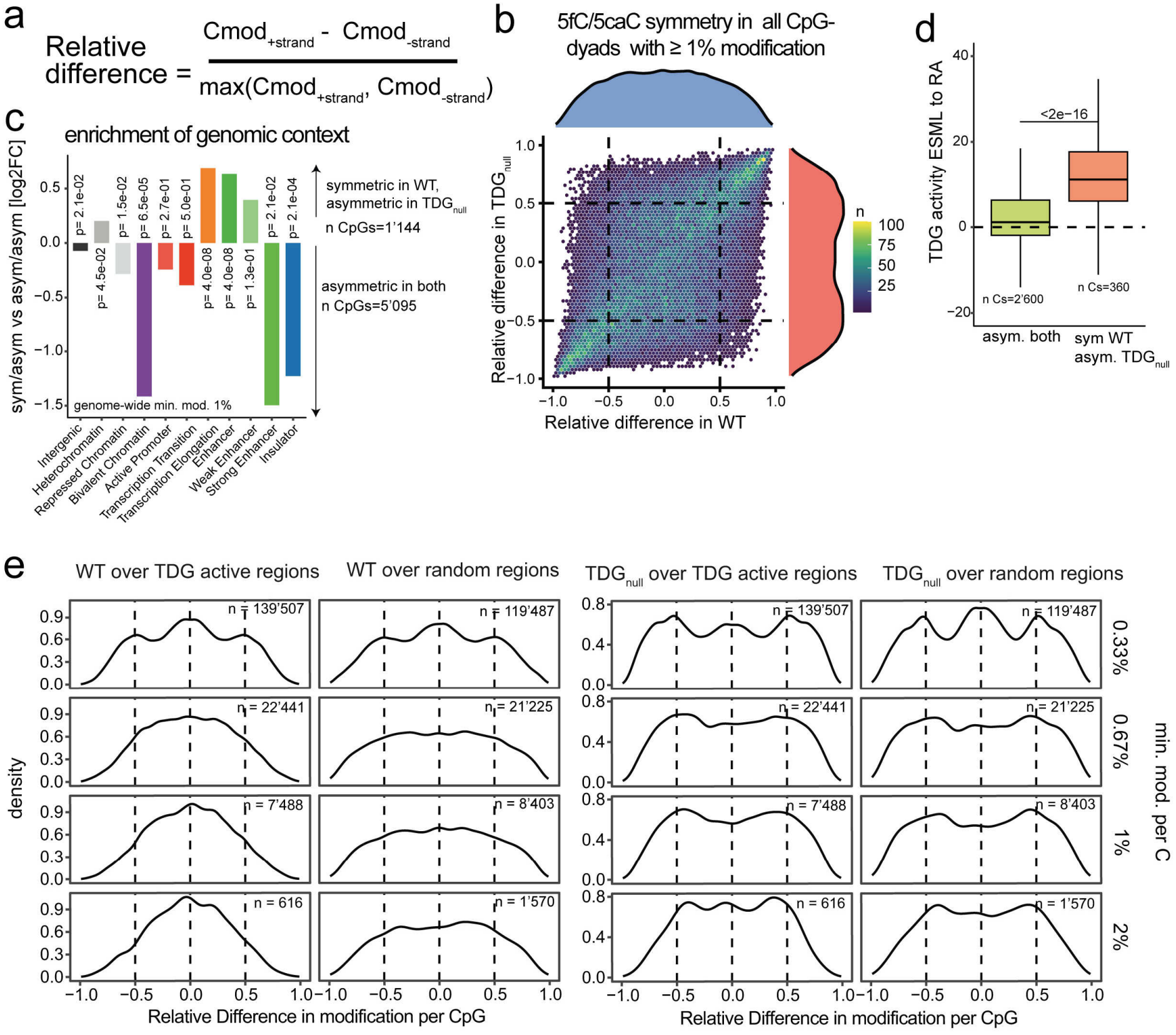
TDG activity maintains modification symmetry at CpG dyads. **a** Calculation for symmetry, where Cmod stands for the % of observed modifications. **b** Hexbin plot to visualize 5fC/5caC strand-symmetry at CpGs with at least 1% modification. Integrated density plots are shown on the side and above. **c** ChromHMM enrichment of CpGs symmetrically modified in WT and asymmetrically in TDG_null_ versus such asymmetrically modified in both. **d** TDG activity of high-confidence CpGs found to be symmetrically modified only in WT or asymmetrically modified in WT and TDG_null_. **e** Distribution of 5fC/5caC strand-symmetry at CpG’s with modification level cutoffs of 0.33%, 0.67%, 1% and 2% for WT and TDG_null_ in 1 kb with high TDG activity (n=157’766) and random 1 kb bins (n=500’000).

### Gene expression plasticity during pluripotency exit can be maintained in absence of TDG-BER, despite elevated 5fC/5caC

Previously, 5mC oxidation has been associated with active regulatory and genic regions. However, how changes in the 5fC/5caC landscape are related to changes in gene expression and whether TDG’s activity contributes to gene expression regulation remains to be resolved. To address this, we examined gene expression by ribodepleted RNA-seq in the same experimental setup. Differential expression analysis throughout the cell state transitions in WT mESCs revealed 424 down- and 770 upregulated genes during the 2i - ESML transition and 499 down- and 795 upregulated genes during the ESML - RA transition (Figure S5a, b). Among the 100 most variable genes across cell state transitions, naïve pluripotency markers (e.g., Tfcp2l1, Sp5, Nr5a2) were strongly expressed in 2i conditions, whereas genes associated with RA-induced mESC differentiation (e.g., Hox genes, Dnmt3a, Cyp26a1) were upregulated upon RA treatment, validating the cell state transitions (Figure S5c). Assessing the differences in gene expression between TDG-proficient and deficient mESCs, revealed only a small number of differentially expressed genes in all three conditions (padj < 0.1, |log2FC| > 0.5, n=16, 15, 28 genes) (Figure S5d). Nonetheless, transcriptional differences between WT and TDG_null_ mESCs became progressively more pronounced with advanced differentiation state, in line with previous observations that expression changes caused by TDG depletion in a pluripotent mESC state are small and get amplified by prolonged exposure to differentiation signals [11]. We then investigated if TDG-dependent gene expression changes in a given condition are associated with changes in 5fC/5caC in associated regulatory regions. Although some condition-specific trends could be seen, e.g. gene upregulation-accompanied accumulation of 5fC/caC in TDG_null_ at enhancers and promoters, the small number of differentially expressed genes do not allow to reach a definite conclusion (Fig. S5e). However, the widespread accumulation of 5fC/5caC at regulatory regions across all conditions and the very few differentially expressed genes argue against a direct link between 5fC/5caC accumulation upon TDG depletion and changes in gene expression under tested conditions. This suggests that, during pluripotency exit, neither elevated 5fC/5caC levels nor the loss of TDG-dependent base excision is sufficient to alter gene expression.

### *5fC/5caC* in promoters and gene bodies correlate with gene expression levels

Previously, it was reported that the expression of a gene positively correlates with 5fC levels in its promoter [16]. To extend these observations, we examined the relationship between gene expression and 5fC/5caC levels at the promoter, gene body, or nearest enhancer in TDG-proficient mESCs cultured in ESML. Indeed, genes with higher expression levels showed elevated 5fC/5caC levels in promoters and this association was even stronger in gene bodies. In contrast, 5fC/5caC levels at the nearest enhancers correlated negatively, albeit weakly, with WT gene expression (Figure 5a). In TDG-deficient mESCs, 5fC/5caC levels were increased across all quintiles of gene expression and at all regions (promoters, gene bodies, and nearest enhancers), indicating that TDG is active irrespective of expression, but with a small dependency on expression level (Figure S6a). Notably, TDG-dependent 5fC/5caC accumulation in gene bodies correlated positively with gene expression indicating high active DNA demethylation levels are associated with high levels of transcription (Figure S6b). In contrast, 5fC/5caC accumulation in gene promoters and, more pronounced, nearest enhancers correlated negatively. These data indicate that active DNA demethylation activity at promoters is not necessary to maintain high transcriptional output in a steady-state, whereas it might contribute to transcriptional elongation. Enhancers show generally high levels of active DNA demethylation, which are however lower when nearby genes are expressed highly.

**Figure 5.**
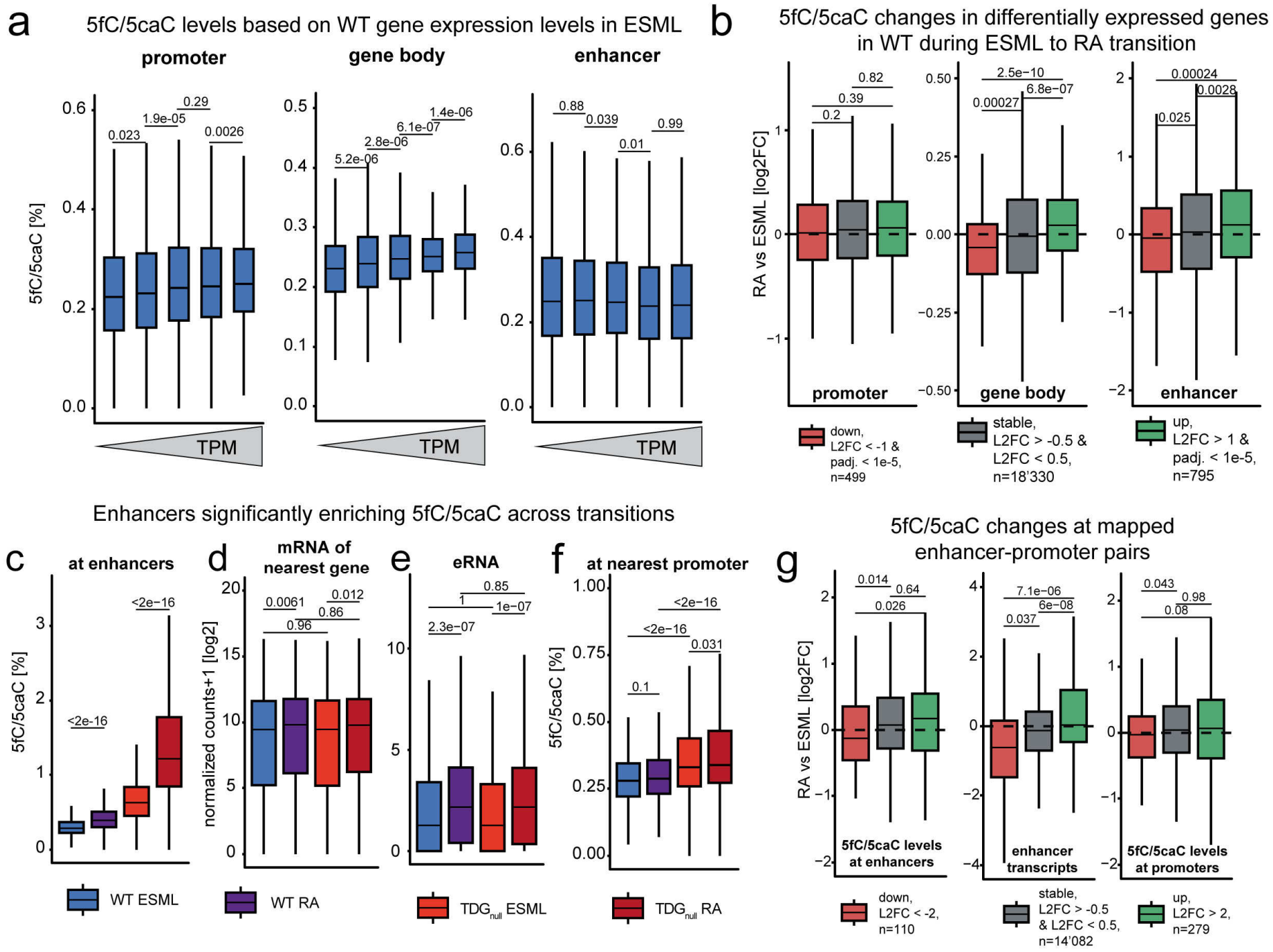
Changes in 5fC/5caC at enhancers predict gene expression changes of nearby genes. **a** Boxplots of mean 5fC/5caC % at indicated regions in WT mESCs under ESML condition. Quintiles were formed based on expression level (i.e., transcript per million, n=26’798 transcripts expressed in WT ESML condition). P-values are calculated by Welch’s T-test on log2-transformed values. **b** Log2 fold change of 5fC/5caC % at indicated regions in WT mESCs for genes significantly downregulated (p.adj < 1e-5 & |log2FC| > 1), stable or upregulated from ESML to RA. **c** 5fC/5caC % at enhancers significantly gaining 5fC/5caC (n=915) from ESML to RA in TDG_null_ mESCs. **d** Transcript counts of nearest genes of enhancers gaining 5fC/5caC from ESML to RA (n = 663). **e** Enhancer transcript levels of enhancer gaining 5fC/5caC from ESML to RA (n=915). **f** 5fC/5caC % at the nearest promoter gaining 5fC/5caC from ESML to RA (n=663). **g** Analysis of enhancer-promoter interaction data, taken from EnhancerAtlas 2.0 [42]. Change in 5fC/5caC levels at enhancers (left), enhancer transcripts (middle) and 5fC/5caC levels of the nearest promoter across the ESML to RA transition in WT mESCs. P-values are calculated by Welch’s t-test.

### Changes in 5fC/5caC at enhancers predict gene expression changes of nearby genes

During the 2i to ESML transition in WT mESCs, promoters of upregulated genes significantly gain5fC/5caC whereas promoters of downregulated genes do not, although the overall effect was small. All gene bodies gain 5fC/5caC and upregulated genes gain significantly more 5fC/5caC across the transition than downregulated and stable genes. At enhancers, a slight increase of 5fC/5caC was observed when the closest gene became upregulated but this change was not significantly different from enhancers of stable or downregulated genes during this transition (Figure S6c). Notably, downregulation of gene expression is not accompanied by loss of 5fC/5caC at any region during exit of naïve pluripotency. This fits the view that 5fC/5caC dynamics are driven mainly by gains, as 5mC and its oxidation products are well known to increase only upon differentiation [37, 43, 44].

Across the ESML to RA transition, we also observed a slight gain of 5fC/5caC at promoters of upregulated genes, but this did not significantly differ from downregulated or stable genes. However, for both, gene bodies and closest enhancers of upregulated genes, we observed an increase of 5fC/5caC, which significantly differed from an actual loss of 5fC/5caC in downregulated genes (Figure 5b). Thus, upon exit from primed pluripotency, changes in 5fC/5caC at gene bodies and enhancers were aligned with the direction of gene expression changes: gains in upregulated genes and losses in downregulated genes.

Next, we changed perspective and examined if enhancers with significant 5fC/5caC gain or loss upon TDG depletion (Figure 2c, d) are associated with transcriptional changes of their nearest gene across the transition from ESML to RA. 5fC/5caC changes across the transition in WT mESCs resembled those in TDG_null_ mESCs (Figure 5c, Figure S6d). The significant gain of 5fC/5caC positively correlated with gene expression change, however the significant loss of 5fC/5caC does not seem to be a good indicator for gene expression changes, (Figure 5d, Figure S6e).

Previous studies reported a positive correlation between mRNA expression and enhancer RNA (eRNA) expression levels [45, 46]. Indeed, enhancers gaining 5fC/5caC show a significant increase of enhancer transcripts over cell state transition. In addition, we observe a weak, but non-significant, reduction in enhancer transcripts at enhancers losing 5fC/5caC (Figure 5e, Figure S6f).

A substantial number of enhancers lay in gene bodies, and to investigate whether the increase in eRNA expression is uncoupled from mRNA expression of the surrounding gene, we separated enhancers within gene bodies (n=457) from such outside of genes (n=458). This revealed that eRNA levels of enhancers significantly accumulating 5fC/5caC, increase regardless of the enhancer localization (Figure S6g). Lastly, we assessed whether enhancer activity potentially affects gene expression through 5fC/5caC changes at the promoters of closest genes. This revealed a mild positive correlation between 5fC/5caC gain at enhancers and 5fC/5caC levels at the closest promoters (Figure 5f), whereas no significant change of promoter 5fC/5caC was found upon 5fC/5caC loss at the nearest enhancer (Figure S6h).

In addition to studying the relationship between the promoter and its nearest enhancer, we also used predicted enhancer-promoter pairs from EnhancerAtlas2.0 [42]. We grouped the genes into downregulated, stable or upregulated depending on their gene expression change across the ESML - RA transition in WT mESCs. We observed a loss of 5fC/5caC at enhancers of downregulated genes that was significantly different from stable or upregulated genes, which tended to increase 5fC/5caC upon RA.(Figure 5g). In parallel, eRNA levels were also significantly lower at enhancers associated with downregulated genes, in comparison to stable and upregulated genes. Again, changes in promoter 5fC/5caC levels across the transition were small and not differing significantly between differentially expressed genes. Together, these results indicate that the extensive changes in 5fC/5caC at enhancers reflect changes in the local mRNA landscape potentially through changes in eRNA expression.

## Discussion

Owing to the scarcity of 5fC and 5caC and the limitations of earlier detection technologies, these marks have been difficult to study in detail. Consequently, even 15 years after the discovery of TET-mediated 5mC oxidation, genome-wide, base-resolution information of 5fC/5caC occurrence is limited, and little is known about how the 5fC/5caC landscape shifts between cell states. Using the mild pyridine borane conversion in an inducible TDG_null_ mESC system, combined with deep-sequencing, we aimed to expand the understanding of the genome-wide 5fC/5caC profile and how TDG depletion affects this landscape across stages of pluripotency and early differentiation.

Previous studies mostly reported 5fC/5caC and their TDG-dependent excision at gene regulatory regions[14–17], coinciding with TET1 and TDG enriching at CpG-rich regulatory regions [17, 31]. More recently, however, Ginno and colleagues showed that DNA methylation by DNMTs and oxidation of 5mC by TETs are not restricted to these regions but occur in all genomic contexts in mESCs [2]. Our genome-wide dataset detects 5fC/5caC in all genomic contexts examined in WT mESCs, in line with TET-mediated oxidation not being restricted to specific genomic contexts. Upon TDG depletion, 5fC/5caC accumulated in all genomic contexts, albeit to varying degrees, consistent with the whole active DNA demethylation pathway, and not only TET activity, operating genome-wide. In TDG-depleted cells, 5fC/5caC levels also increased with the TET activity reported by Ginno et al. [2], indicating a coordination between TET and TDG activities that may, at least in part, reflect the TET-mediated stimulation of TDG [10]. Then we analyzed our PB-seq data over regions identified by affinity-based enrichment of 5fC/5caC in TDG-depleted mESCs [14, 15], we observed a very strong but narrow window of TDG-dependent accumulation, suggesting that affinity-based methods preferentially enrich regions with relatively isolated but strong 5fC/5caC marks. These studies also reported that 5fC/5caC accumulation is most prominent at enhancers [14, 15], and neuronal enhancers are hotspots for SSBs generated by active DNA demethylation [47]. Both agree with the strongest TDG-dependent accumulation of 5fC/5caC at enhancers in our data. In contrast, 5fC/5caC at CTCF-binding sites and bivalent promoters was abundant but showed little TDG-dependent turnover. The tolerance of CTCF binding for 5caC [38] is compatible with this, but our data cannot distinguish whether the modifications at these sites are protected from excision or simply not turned over.

Changes of the 5fC/5caC landscape across the cell state transitions in TDG_null_ mESCs followed similar trajectories as in TDG-proficient mESCs (Figure 2), with barely disturbed expression patterns (Figure S5), although 5fC/5caC accumulated globally upon TDG-depletion. This raises the question of why mESCs maintain continuous TDG-dependent turnover, especially at enhancers and gene bodies, without directly affecting gene expression. One possible explanation is a contribution of TDG to CpG-dyad modification symmetry, which was most evident at enhancers and gene bodies, where asymmetric modification was more pronounced in the absence of TDG. Because modification symmetry influences transcription factor (TF) binding [38, 48, 49], TDG-dependent turnover at enhancers may fine-tune TF binding. TDG-dependent turnover of 5fC/5caC has also been proposed to regulate the binding of CTCF or p300 [15, 36]. Beyond the direct effects of the modified bases on TF binding, BER can also induce local chromatin rearrangements [50] or enable restoration of 5mC, either of which could restrict TF binding. Taken together, and in light of the established role of TET-dependent demethylation in preventing hypermethylation of regulatory regions [53, 54], we propose that TET-TDG-dependent active DNA demethylation helps to keep 5fC/5caC at a low base level and the modification symmetric, thereby potentially contributing to the orchestration of TF binding. These interpretations rest on population-level measurements and cannot show whether symmetry or asymmetry occurs within individual cells.

The finding that 5fC/5caC changes across transitions still occur in the absence of TDG indicates that they are largely driven by TET activity and passive dilution over cell divisions. In the investigated time frame, cells undergo roughly two divisions between the 2i and RA conditions (about 0.5–0.8 in the first and 1.4 in the second transition), and each division is expected to dilute 5fC/5caC by half. Surprisingly, even after correcting for passive dilution, 5fC/5caC loss in TDG depleted mESCs was not fully explained by cell division at 131 of 136 and 457 of 924 bins with a significant loss in the first and second transition, respectively, and at up to 20% of sufficiently covered bins. A comparable fraction of single cytosines showed negative TDG activity (35% and 22%). Some of this signal is likely attributable to technical and biological noise, such as incomplete conversion, limited coverage at very low modification levels, and cell-to-cell heterogeneity in division rates that a population-averaged correction cannot capture.

Reduced site-specific TET activity in the absence of TDG could also contribute. Nevertheless, our data suggest that parts of the genome experience TDG- and passive dilution-independent loss of 5fC/5caC. No alternative mechanism for active removal of 5fC/5caC has been established, but TDG- and passive dilution-independent removal has been shown in zygotes [34]. Follow-up studies found that the glycosylase Uracil-DNA glycosylase 2 (UNG2) can reduce genomic 5fC and 5caC levels. However, it is unclear how UNG2 achieves this, as there is no evidence for catalytic activity of UNG2 on 5caC or 5fC in-vitro and the UNG2-dependent excision of 5-carboxyuracil is unlikely, as no deaminase is known to generate this intermediate [51]. The Nei-like 1 (NEIL1) glycosylases excises 5caC in vitro [52] and NEIL1 and NEIL2 stimulate the processing of 5fC/5caC by TDG in Xenopus [53]. In summary, although other DNA glycosylases have been proposed to excise 5fC/5caC, clear evidence is missing, and the mechanism underlying the TDG- and passive dilution-independent loss of 5fC/5caC in mESCs remains to be elucidated.

TET proteins are essential to prevent DNA hypermethylation of developmental gene promoters, highlighting the crucial contribution of active DNA demethylation to stem cell maintenance and differentiation [54, 55]. These conclusions were, however, drawn mostly on the basis measurements of 5mC rather than on the products of TET activity, 5fC and 5caC. Our findings suggest that TET-activity, reflected by 5fC/5caC levels at promoters and in gene bodies correlates with gene expression in WT mESCs. Across transitions, changes in gene expression were accompanied by changes in 5fC/5caC at gene bodies and nearest enhancers. During the ESML to RA transition, this remained true for both 5fC/5caC gains in upregulated genes and losses in downregulated ones. During the 2i to ESML transition, only 5fC/5caC gains at gene bodies of upregulated genes were detected. At enhancers, 5fC/5caC gains were a better indicator of expression changes than losses. Notably, a previous study in human dendritic cells showed that gene activation precedes DNA demethylation at distal enhancers [56]. It therefore remains to be elucidated whether the enhanced turnover of 5mC at enhancers is a byproduct of the gene expression changes or if it is driving such changes during early differentiation. Interestingly, change in TET-activity across transitions at enhancers, reflected by changes in 5fC/5caC levels, also correlated with the expression of eRNAs, which are crucial regulators of productive transcription [57]. This provides a further link between TET-mediated oxidation of 5mC and transcriptional regulation.

Previously, we and others reported that TDG-dependent active DNA demethylation contributes to the transcriptional control during mESC differentiation [11, 58] and during the differentiation of induced pluripotent stem cells (iPSCs)-derived neurons [59]. Under the pluripotency and early differentiation conditions used here, however, TDG-dependent changes in gene expression were scarce, and we found no evidence for a direct association between 5fC/5caC excision and expression differences upon TDG depletion. This stands in contrast to the observed changes in TET-activity, and consequential changes in 5fC/5caC levels, at differentially expressed genes across transitions. This suggests that neither the elevated base level of 5fC/5caC nor the lack of their excision significantly affects steady-state RNA levels in these conditions, in line with our previous finding that prolonged differentiation is required to detect TDG-dependent gene expression changes [11]. While certain studies implicate a role for TDG in lineage commitment of tissue stem cells due to increased 5fC/5caC levels upon TDG depletion, this may as well be correlative rather than causal in terms of gene activation or inactivation [60]. More recently, a report from pluripotent embryonal carcinoma cells, states that the observed TDG-dependent gene expression changes are not accompanied by enrichment of 5fC/5caC in regulatory regions of these genes [61].

Taken together, these findings suggest that TDG’s contribution to gene expression through excision and BER is cell-type, stimulus and genomic locus-dependent. It becomes evident only in particular contexts such as prolonged differentiation or stress induction [62], most likely because fast and precise expression changes in a more restrictive chromatin are necessary. TDG’s general contribution to gene regulation is arising from a combined non-catalytic coordination of TF binding as well as its excision of 5fC/5caC.

## Acknowledgements

We thank Ina Nissen, Philippe Demougin, and Christian Beisel from the Genomics Facility Basel for their support and services. We thank Robert Ivanek for generating the Tdg construct.gtf file. Calculations were performed at sciCORE (http://scicore.unibas.ch/) scientific computing center at University of Basel. During preparation of the original draft Perplexity (Auto model selection, 2026) was used to rephrase author-written text to improve clarity, grammar, and readability. All AI-suggested revisions were reviewed and edited by the authors. The graphical abstract was drafted with the assistance of Claude (Opus 5, Anthropic), based on the authors’ design and specifications, and was reviewed and edited by the authors.

## Author contributions

Conceptualization: T.M., S.D.S, P.S.; Methodology: T.M., S.D.S.; Investigation: T.M., S.D.S., J.W.; Visualization: T.M., S.D.S.; Funding acquisition: P.S.; Project administration: P.S., S.D.S; Supervision: S.D.S., P.S.; Writing – original draft: T.M.; Writing – review & editing: T.M., S.D.S., P.S.

## Data availability

Public datasets used in this study are: BioTDG ChIP (GSE55660), fC-seal (GSE41545), 5fC-DIP & 5caC-DIP (GSE42250), TET1 ChIP (GSE26833). The PB-Seq (GSE361018) and RNA-Seq (GSE361014) are deposited in the GEO repository. Other data and scripts can be provided upon request.

