## Supplementary Figures for "Active DNA demethylation upon pluripotency exit is affected by chromatin context and maintains 5fC/5caC symmetry at CpG-dyads"

**a**

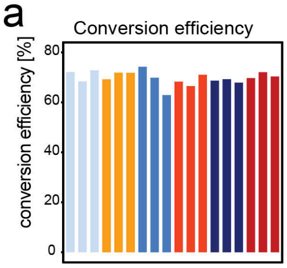


**b**

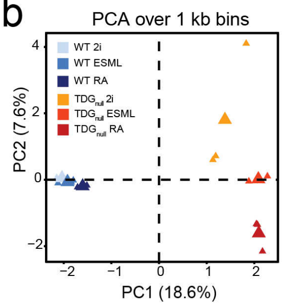


**c**

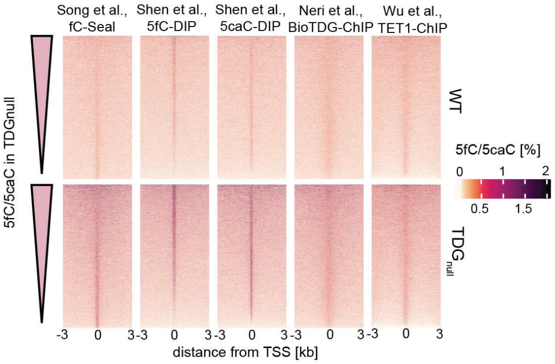


**d**

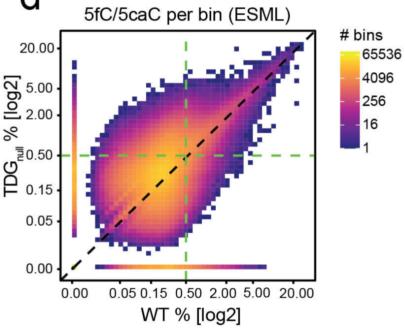


**e**

| number of bins with higher 5fC/5caC in | total | significant |
| --- | --- | --- |
| **WT mESCs** | $7.89x10^5$ | $2.29x10^3$ |
| **TDG$_{null}$ mESCs** | $1.61x10^6$ | $1.58x10^5$ |

**f**

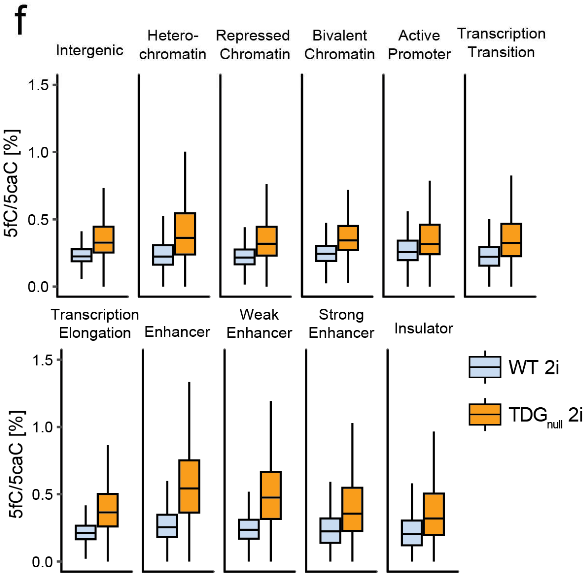


**g**

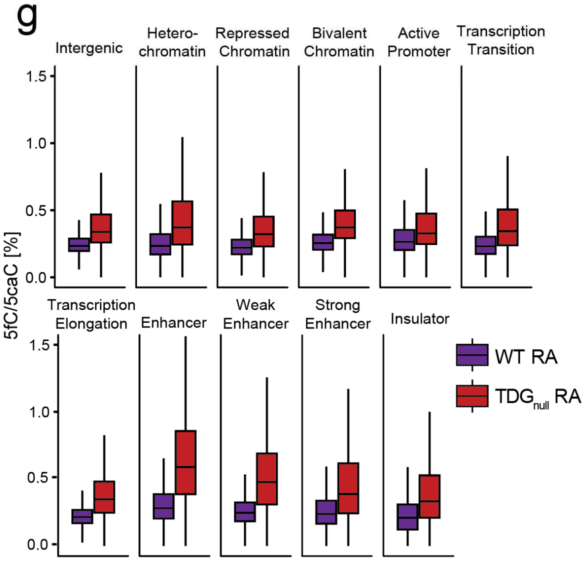


**h**

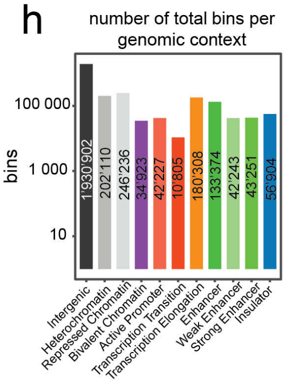


**i**

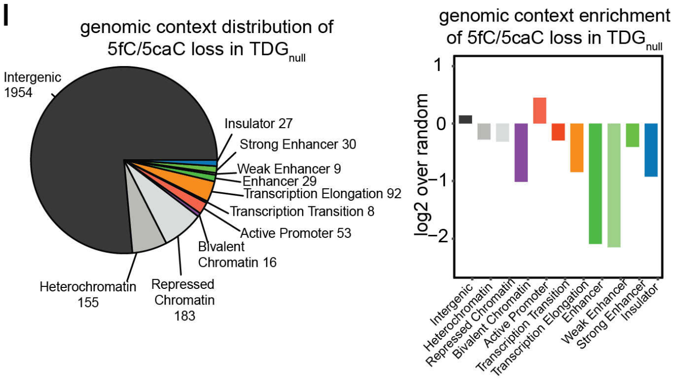

***Figure S1, relating to Figure 1, WGPBS extends previously reported data on 5fC/5caC abundance***

***a*** *Mean 5fC to T conversion efficiency in % converted 5fCs for each sample, estimated by conversion of a spike-in fragment generated by PCR with a 1:10 5f-dCTP to dCTP ratio.* ***b*** *Principal component analysis of 5fC/5caC levels in 1 kb bins (n = 2’492’665).* ***c*** *Heatmaps of 5fC/5caC in 50 bp bins over 20k randomly sampled peak regions (peak center +/- 3’000 bp) for WT (top) and* $TDG_{null}$ *(bottom), regions were ordered by 5fC/5caC levels in* $TDG_{null}$ *mESCs.* ***d*** *Hexbin of the per-bin 5fC/5caC level over all bins.* ***e*** *Number of bins with higher 5fC/5caC levels for each genotype.* ***f, g*** *5fC/5caC modification levels over the different chromatin states in 2i (**f**) and RA (**g**).* ***h*** *Total number of 1 kb bins overlapping with each chromatin state.* ***i*** *Distribution (left) and log2 enrichment of the distribution (right) of the 2’291 bins with enriched 5fC/5caC levels in TDG proficient mESCs compared to the same number of randomly sampled regions.*

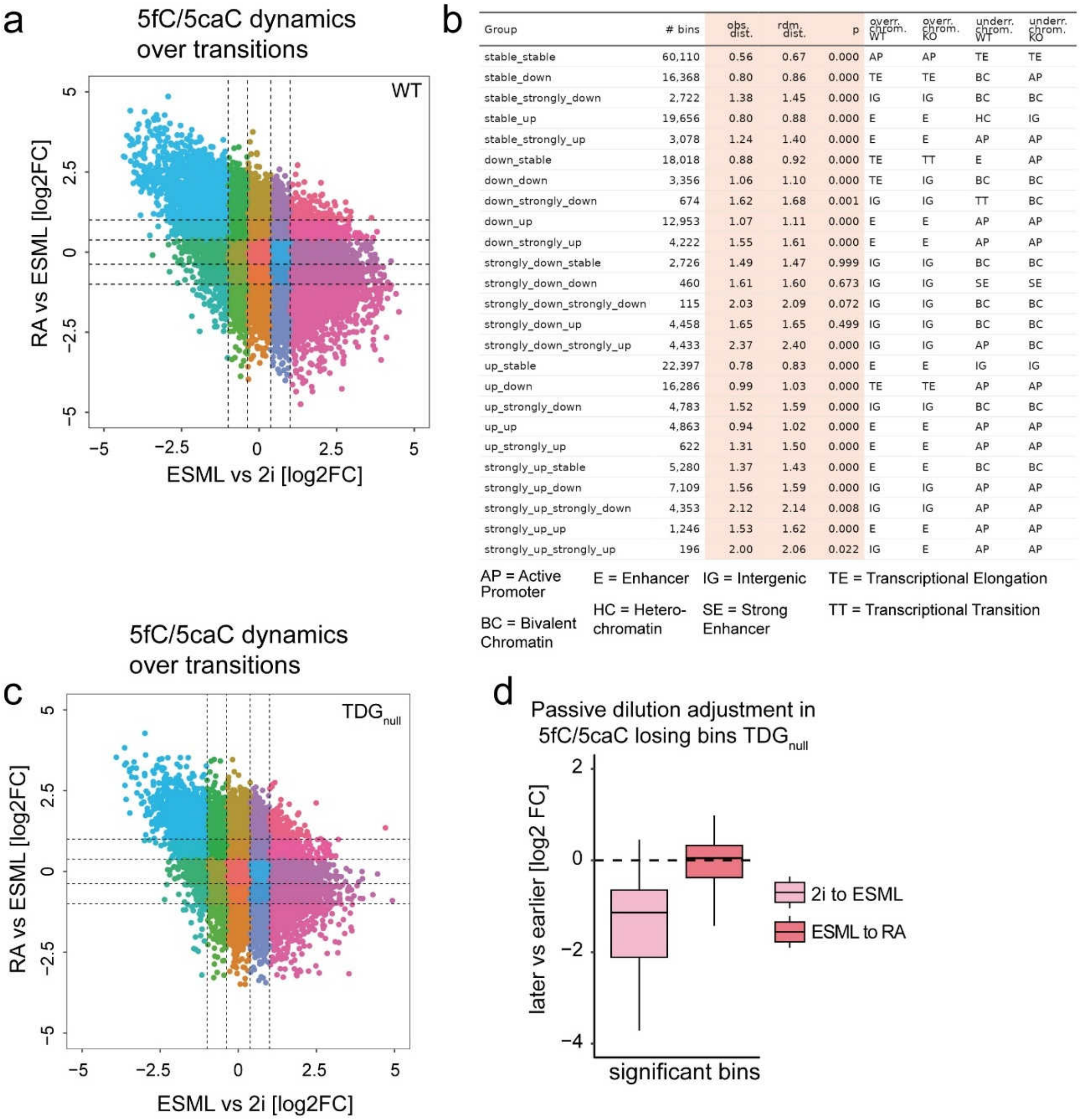



b

| Group | # bins | obs. dist. | rdm. dist. | p | overr. chrom. WT | overr. chrom. KO | underr. chrom. WT | underr. chrom. KO |
|---|---|---|---|---|---|---|---|---|
| stable_stable | 60,110 | 0.56 | 0.67 | 0.000 | AP | AP | TE | TE |
| stable_down | 16,368 | 0.80 | 0.86 | 0.000 | TE | TE | BC | AP |
| stable_strongly_down | 2,722 | 1.38 | 1.45 | 0.000 | IG | IG | BC | BC |
| stable_up | 19,656 | 0.80 | 0.88 | 0.000 | E | E | HC | IG |
| stable_strongly_up | 3,078 | 1.24 | 1.40 | 0.000 | E | E | AP | AP |
| down_stable | 18,018 | 0.88 | 0.92 | 0.000 | TE | TT | E | AP |
| down_down | 3,356 | 1.06 | 1.10 | 0.000 | TE | IG | BC | BC |
| down_strongly_down | 674 | 1.62 | 1.68 | 0.001 | IG | IG | TT | BC |
| down_up | 12,953 | 1.07 | 1.11 | 0.000 | E | E | AP | AP |
| down_strongly_up | 4,222 | 1.55 | 1.61 | 0.000 | E | E | AP | AP |
| strongly_down_stable | 2,726 | 1.49 | 1.47 | 0.999 | IG | IG | BC | BC |
| strongly_down_down | 460 | 1.61 | 1.60 | 0.673 | IG | IG | SE | SE |
| strongly_down_strongly_down | 115 | 2.03 | 2.09 | 0.072 | IG | IG | BC | BC |
| strongly_down_up | 4,458 | 1.65 | 1.65 | 0.499 | IG | IG | BC | BC |
| strongly_down_strongly_up | 4,433 | 2.37 | 2.40 | 0.000 | IG | IG | AP | BC |
| up_stable | 22,397 | 0.78 | 0.83 | 0.000 | E | E | IG | IG |
| up_down | 16,286 | 0.99 | 1.03 | 0.000 | TE | TE | AP | AP |
| up_strongly_down | 4,783 | 1.52 | 1.59 | 0.000 | IG | IG | BC | BC |
| up_up | 4,863 | 0.94 | 1.02 | 0.000 | E | E | AP | AP |
| up_strongly_up | 622 | 1.31 | 1.50 | 0.000 | E | E | AP | AP |
| strongly_up_stable | 5,280 | 1.37 | 1.43 | 0.000 | E | E | BC | BC |
| strongly_up_down | 7,109 | 1.56 | 1.59 | 0.000 | IG | IG | AP | AP |
| strongly_up_strongly_down | 4,353 | 2.12 | 2.14 | 0.008 | IG | IG | AP | AP |
| strongly_up_up | 1,246 | 1.53 | 1.62 | 0.000 | E | E | AP | AP |
| strongly_up_strongly_up | 196 | 2.00 | 2.06 | 0.022 | IG | E | AP | AP |

AP = Active Promoter
BC = Bivalent Chromatin
E = Enhancer
HC = Hetero-chromatin
IG = Intergenic
SE = Strong Enhancer
TE = Transcriptional Elongation
TT = Transcriptional Transition



***Figure S2, relating to Figure 2, $TDG_{null}$ mESCs faithfully reveal high TET and TDG activity at enhancers across cell state transitions***

***a*** *5fC/5caC changes occurring over indicated differentiation transitions in WT mESC (n of bins =220’774).* ***b*** *Overview table of all investigated bins in* ***a***. *“Group” indicates the dynamic changes over transitions. “# bins” indicates how many bins in WT mESCs per group. “obs. dist”, observed Euclidean distance between matching bins in WT and $TDG_{null}$. “rdm. dist”, mean distance which was generated by a permutation test with 1’000 repetitions. “p”, p-value of the permutation test. “overr. chrom. WT”, chromatin state which is most overrepresented vs random in WT. Column 7, “overr. chrom. KO”, chromatin state which is most overrepresented vs random in $TDG_{null}$. “underr. chrom. WT”, chromatin state which is least overrepresented vs random in WT. “underr. chrom. KO”, chromatin state which is least overrepresented vs random in $TDG_{null}$.* ***c*** *5fC/5caC % per bin in significantly altered bins over transitions in $TDG_{null}$ mESCs. Bins significantly gaining 5fC/5caC from 2i to ESML (left), and from ESML to RA (right).****c*** *Scatterplot of the 5fC/5caC changes occurring over indicated differentiation transitions in $TDG_{null}$ mESC (n of bins =220’774).* ***d*** *Cell cycle adjusted, relative 5fC/5caC values of the bins significantly losing 5fC/5caC in $TDG_{null}$ over transitions.*

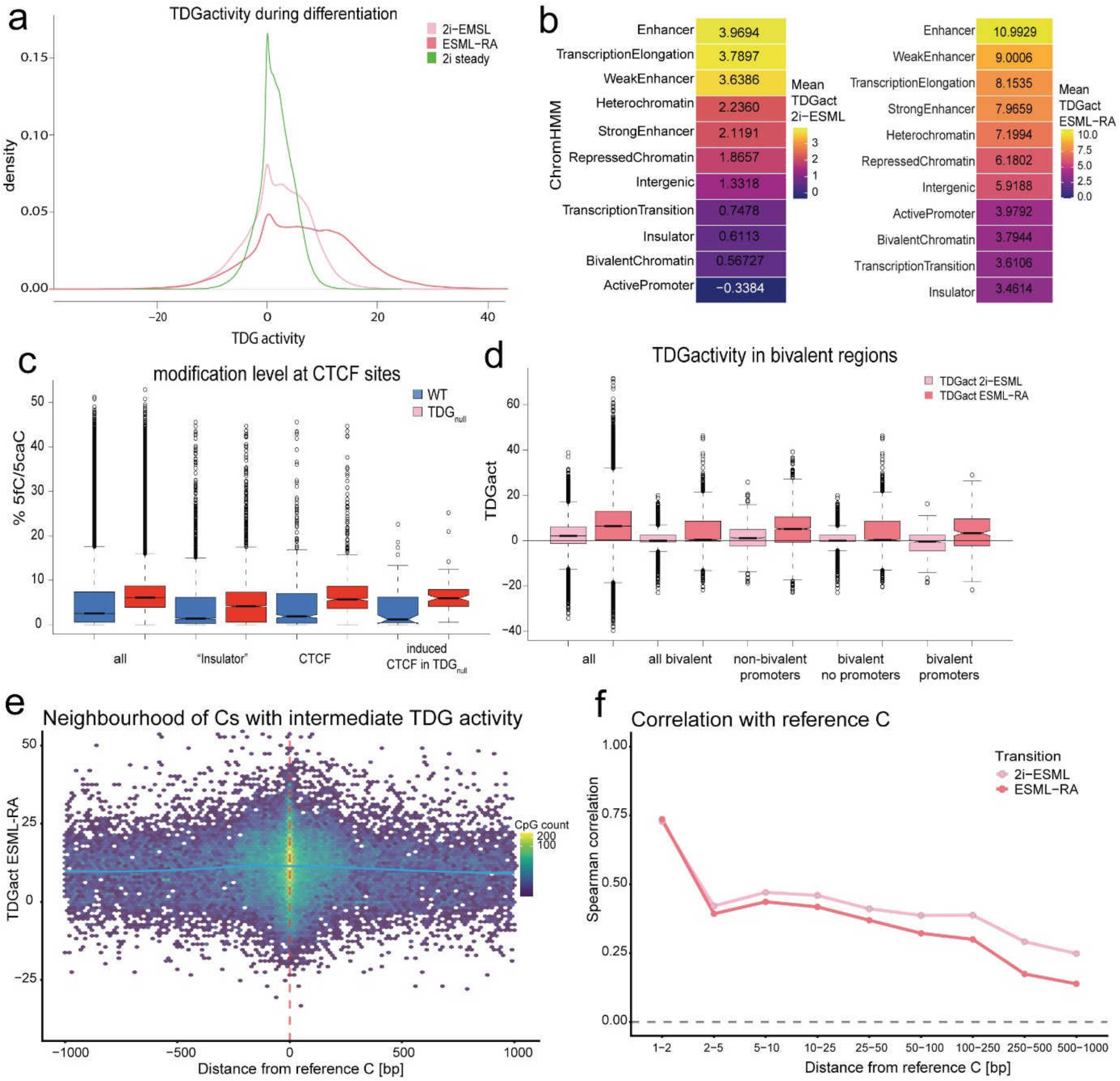



***Figure S3, relating to Figure 3, TDG activity at single cytosines uncovers its genomic distribution, regional extent and context-specific regulation of 5fC/5caC turnover***

***a*** *TDG activity as in Figure 3b but as density plot**.*** ***b*** *Mean TDG activity of high-confidence CpGs within indicated chromHMM domain, per transition.* ***c*** *Percent 5fC/5caC modification of CpGs within Insulator domains or CTCF-bound regions.* ***d*** *TDG activity across bivalent chromatin regions.* ***e*** *Hexbin plot displaying the TDG activity of neighboring CpGs in relation to 25’000 reference CpGs with intermediate (10-20) TDG activity. The blue line indicates a smoothed conditional mean (loess) regression.* ***f*** *Spearman correlation between reference and neighboring CpGs within indicated intervals were calculated. Reference CpGs were excluded and a minimum of three valid pairs was required per interval.*

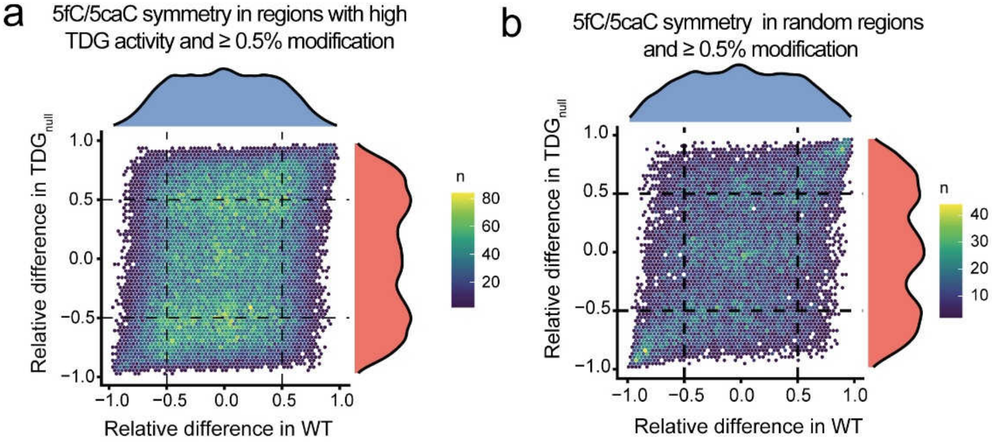


***Fig S4, related to Fig 4, TDG activity maintains modification symmetry at CpG dyads***
***a, b*** *Hexbin plots to visualize 5fC/5caC strand-symmetry at CpGs with at least 0.5% modification in the 157’766 bins significantly enriching 5fC/5caC in* $TDG_{null}$ *compared to WT mESCs (****a****, n=55’067 CpGs) and the same number of random bins (****b****, n=17’225 CpGs). Integrated density plots are shown on the side and above.*

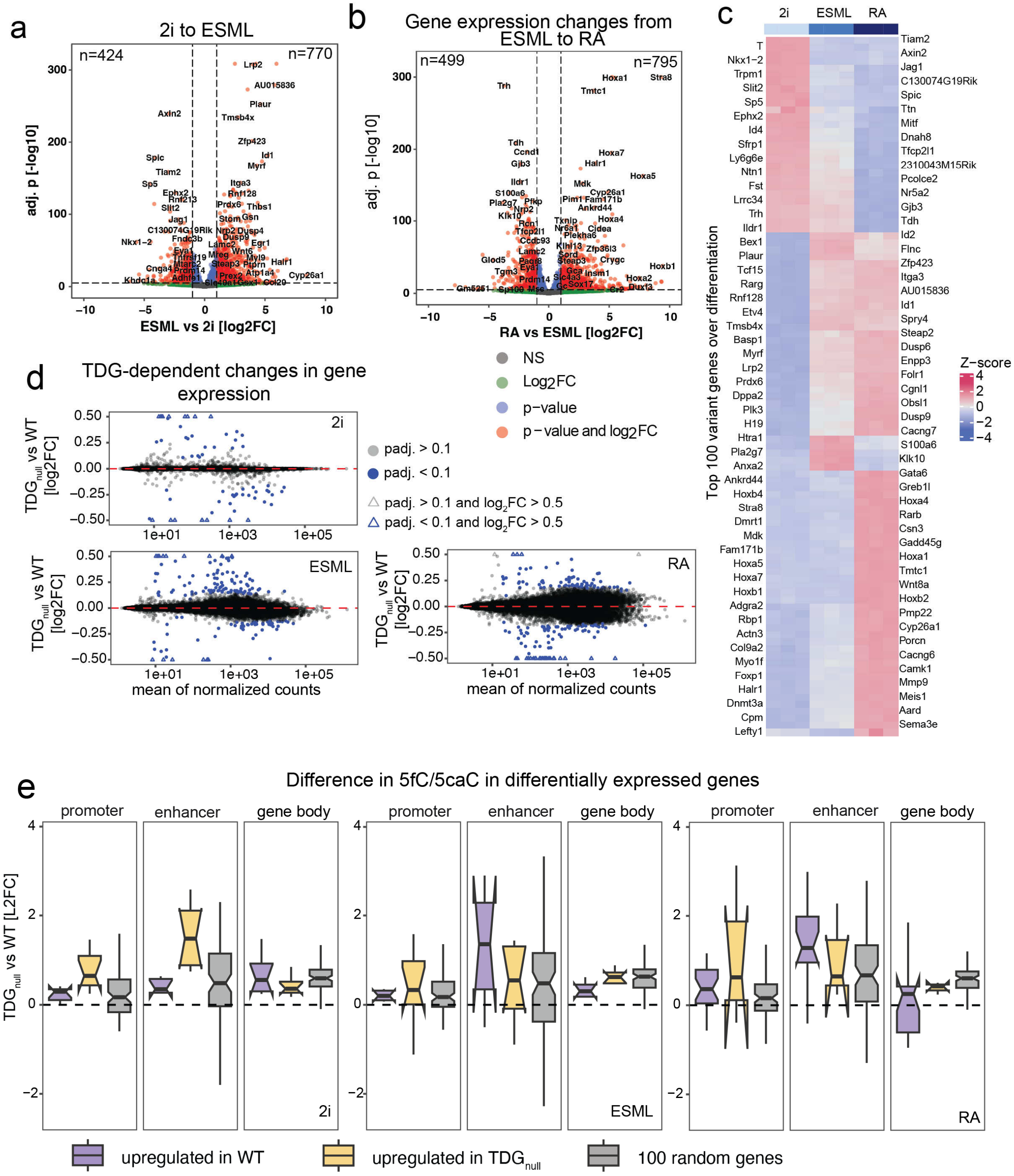


***Figure S5, relating to Figure 5, Changes in 5fC/5caC at enhancers predict gene expression changes of nearby genes***
***a, b** Volcano plot of differential gene expression analysis in WT mESCs between 2i and ESML (**a**) and ESML to RA (**b**) (n=23’937). **c** Heatmap of the 100 genes with the most variance between the different time points in WT mESCs**. d** MAplots for the gene expression changes in WT vs $TDG_{null}$ mESCs, under 2i conditions (left, top), ESML (left, bottom) and RA (right). Triangles at the border indicate values outside the y-axis range (n =23’937). **e** Difference in 5fC/5caC in $TDG_{null}$ vs WT mESCs for the different conditions; 2i (left, up in WT = 8, up in $TDG_{null}$ = 9) ESML (middle, up in WT = 6, up in $TDG_{null}$ = 9) and RA (right, up in WT = 25, up in $TDG_{null}$ = 3).*

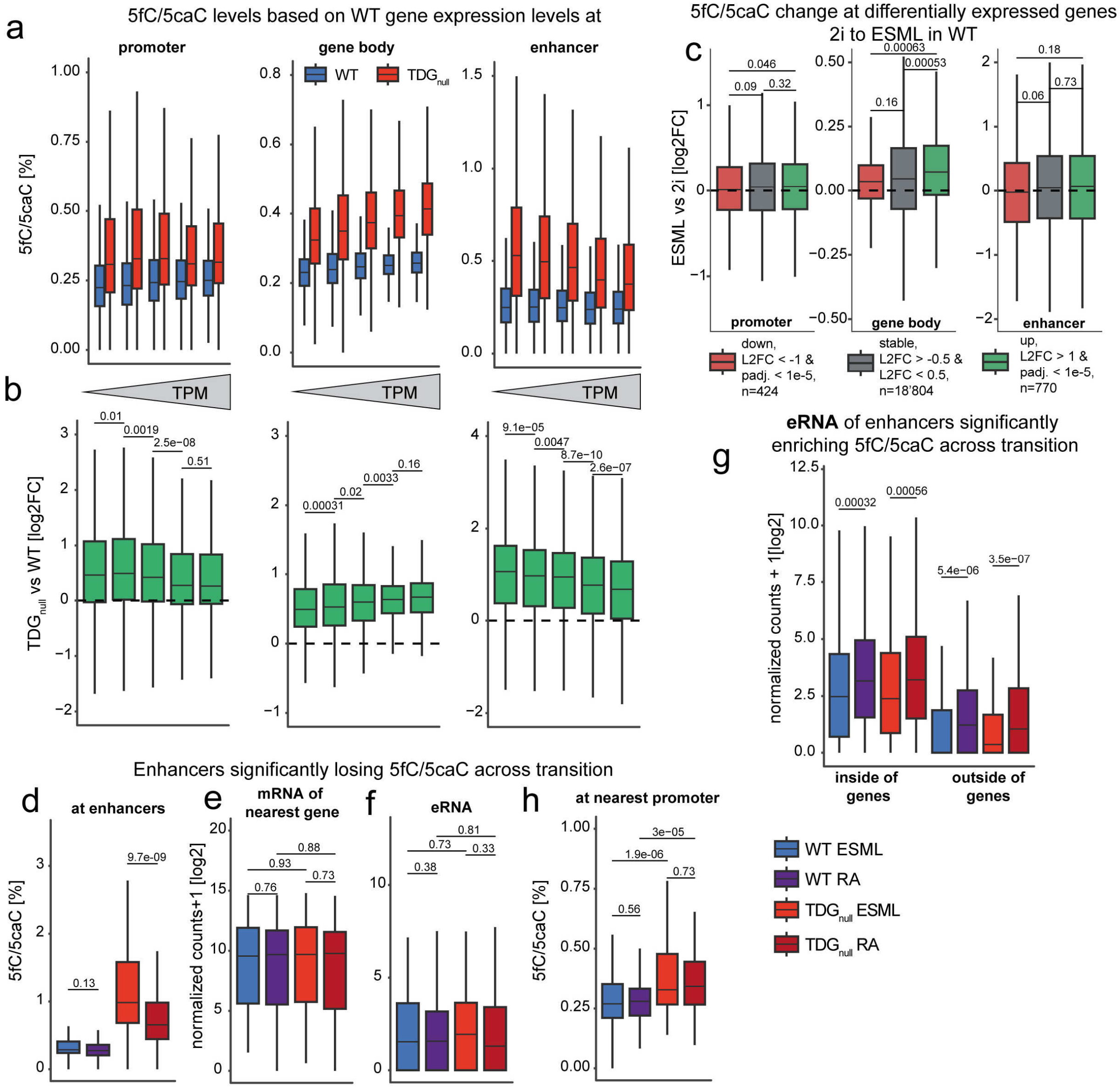


***Figure S6, relating to Figure 5, Changes in 5fC/5caC at enhancers predict gene expression changes of nearby genes***
***a*** *5fC/5caC % at indicated regions in WT (blue) and KO (orange) mESCs in ESML. Quintiles were formed based on WT expression level (i.e., transcript per million).* ***b*** *Log2 fold change of 5fC/5caC levels between* $TDG_{null}$ *and WT mESCs by WT gene expression.* ***c*** *Log2 fold change of 5fC/5caC levels at indicated regions in WT mESCs for genes significantly downregulated (p.adj < 1e-5 & |log2FC| > 1), stable or upregulated from 2i to ESML.* ***d*** *5fC/5caC levels at enhancers significantly losing 5fC/5caC in WT (n = 158).* ***e*** *Transcript counts of nearest genes of enhancers losing 5fC/5caC (n=134).* ***f*** *Enhancer transcript levels of enhancer losing 5fC/5caC (left, n=158).* ***g*** *Enhancer transcript levels of enhancers gaining 5fC/5caC over ESML to RA transition, split into such within genes (n=457) and such outside of genes (n=458) from Figure 4 e.* ***h*** *Boxplots of 5fC/5caC levels at the nearest promoter of enhancers losing 5fC/5caC from ESML to RA (n=134). P-values are calculated by Welch's t-test.*

**Spike-in sequence 5’ – 3’:**

CGGTGTAGGTCGTTCGCTCCAAGCTGGGCTGTGTGCACGAACCCCCCGTTCAGCCCGACCGCTGCGCCTTATCCGGT
AACTATCGTCTTGAGTCCAACCCGGTAAGACACGACTTATCGCCACTGGCAGCAGCCACTGGTAACAGGATTAGCAG
AGCGAGGTATGTAGGCGGTGCTACAGAGTTCTTGAAGTGGTGGCCTAACTACGGCTACACTAGAAGGACAGTATTTG
GTATCTGCGCTCTGCTGAAGCCAGTTACCTTCGGAAAAAGAGTTGGTAGCTCTTGATCCGGCAAACAAACCACCGCT
GGTAGCGGTGGTTTTTTTGTTTGCAAGCAGCAGATTACGCGCAGAAAAAAAGGATCTCAAGAAGATCCTTTGATCTT
TTCTACGGGGTCTGACGCTCAGTGGAACGAAAACTCACGTTAAGGGATTTTGGTCATGAACAATAAAACTGTCTGCT
TACATAAACAGTAATACAAGGGGTGTTATGAGCCATATTCAACGGGAAACGTCTTGCTCTAGGCCGCGATTAAATTC
CAACATGGATGCTGATTTATATGGGTATAAATGGGCTCGCGATAATGTCGGGCAATCAGGTGCGACAATCTATCGAT
TGTATGGGAAGCCCGATGCGCCAGAGTTGTTTCTGAAACATGGCAAAGGTAGCGTTGCCAATGATGTTACAGATGAG
ATGGTCAGACTAAACTGGCTGACGGAATTTATGCCTCTTCCGACCATCAAGCATTTTATCCGTACTCCTGATGATGC
ATGGTTACTCACCACTGCGATCCCCGGGAAAACAGCATTCCAGGTATTAGAAGAATATCCTGATTCAGGTGAAAATA
TTGTTGATGCGCTGGCAGTGTTCCTGCGCCGGTTGCATTCGATTCCTGTTTGTAATTGTCCTTTTAACAGCGATCGC
GTATTTCGTCTCGCTCAGGCGCAATCACGAATGAATAACGGTTTGGTTGATGCGAGTGATTTTGATGACGAGCGTAA
TGGCTGGCCTGTTGAACAAGTCTGGAAAGAAATGCATAAACTTTTGCCATTCTCACCGGATTCAGTCGTCACTCATG
GTGATTTCTCACTTGATAACCTTATTTTTGACGAGGGGAAATTAATAGGTTGTATTGATGTTGGACGAGTCGGAATC
GCAGACCGATACCAGGATCTTGCCATCCTATGGAACTGCCTCGGTGAGTTTTCTCCTTCATTACAGAAACGGCTTTT
TCAAAAATATGGTATTGATAATCCTGATATGAATAAATTGCAGTTTCATTTGATGCTCGATGAGTTTTTCTAAGAAT
TAATTCATGAGCGGATACATATTTGAATGTATTTAGAAAAATAAACAAATAGGGGTTCCGCGCACATTTCCCCGAAA
AGTGCCACCTAAATTGTAAGCGTTAATATTTTGTTAAAATTCGCGTTAAATTTTTGTTAAATCAGCTCATTTTTTAA
CCAATAGGCCGAAATCGGCAAAATCCCTTATAAATCAAAAGAATAGACCGAGATAGGGTTGAGTGTTGTTCCAGTTT
GGAACAAGAGTCCACTATTAAAGAACGTGGACTCCAACGTCAAAGGGCGAAAAACCGTCTATCAGGGCGATGGCCCA
CTACGTGAACCATCACCCTAATCAAGTTTTTTGGGGTCGAGGTGCCG

**Spike-in forward primer sequence 5’ – 3’:** CGG TGT AGG TCG TTC GCT CCA

**Spike-in reverse primer sequence 5’ – 3’:** CGG CAC CTC GAC CCC AAA A
